# Habit, not knowledge: LLMs fall back on a protein’s typical direction when recalling signed regulatory interactions

**DOI:** 10.64898/2026.12.02.770745

**Authors:** Syed Tauheed, Faisal F. Khan

## Abstract

Large language models (LLMs) are increasingly being used to interpret molecular interaction data, which assumes they have reliable knowledge of which proteins activate or inhibit others. Whether the interaction knowledge inside these models is reliable cannot be read from a single accuracy figure. Most proteins act in one direction on most partners, so a model can score well by predicting the direction a protein usually follows (its habit) without knowing specific relationships.

We built SigHabitBench to separate knowledge from habit. For 108 human proteins with a clear habit, we took two similarly well-documented OmniPath interactions: one following the habit, one contradicting it. We asked LLMs whether each protein stimulates or inhibits each partner, allowing them to abstain from answering. Half the correct answers are “stimulates” and half “inhibits”, so random guessing and always following the habit both score 50%.

Across fourteen models from eight developers, accuracy was lower on habit-contradicting interactions, by a median 36.5 percentage points (95% CI 29.5–45.1). That is, when answering, models were usually right if the correct answer matched the protein’s habit (63–90% correct) and often wrong if it did not (23–52% correct; no model significantly above chance). Abstention was similar in both cases, so the gap reflects wrong answers rather than caution. The gap survived answer-order reversal and stricter ground truth. Asked what each protein usually does, models named habits matching their errors.

The results indicate LLM accuracy here largely reflects habit, not knowledge of individual interactions. LLMs are least reliable where a protein departs from its habit.

## Introduction

Signed regulation is the atomic unit of mechanistic reasoning in cell biology. Every field from drug design to cancer biology relies on the accumulated knowledge of these regulatory interactions to make translational inferences and to elucidate the mechanics underlying suspected causal factors (Coelho et al., 2013; Li et al., 2017). Large Language Models (LLMs) have emerged as a key instrument in biomedical research (Fahrner et al., 2025). They power tools that rely on them for knowledge retrieval (Wang et al., 2025), understanding biomedical descriptions (Wu et al., 2024; Hu et al., 2025), and calling relevant tools based on those descriptions to run analyses (Huang et al., 2026; Bu et al., 2026; Zhou et al., 2024; Jin et al., 2025) increasingly without a human-in-the-loop for supervision (Ferber et al., 2025). As LLM adoption in this domain increases, we aimed to investigate the depth and robustness of the biomedical knowledge found in these models, particularly in the domain of cell-signalling.

While many LLM benchmarks have emerged in the biomedical literature, they primarily focus on their performance on tasks such as biomedical QA (Krithara et al., 2023), medical exam-style multiple-choice reasoning (Yao et al., 2024), and broad biology subject knowledge within general academic testing (MMLU Biology subjects; Hendrycks et al., 2021). Some, like BioCoder (Tang et al., 2024) and GeneBenchPro (Li et al., 2026), measure how good models are at generating bioinformatics-specific code or performing various step-by-step scientific analyses, respectively.

Benchmarks that probe gene-level knowledge directly test properties of single entities, such as nomenclature, genomic location and function (Shang et al., 2025; Huang et al., 2026). Where relations between entities are tested, scores are pooled across all pairs. BIOME-Bench (Wei et al., 2025) reports accuracy over a twenty-label relation vocabulary and observes that models fall back on generic labels when uncertain. Two studies ask directly about regulatory sign — over KEGG gene pairs (Azam et al., 2024) and over transcription factor–target pairs (Noel et al., 2025) — and both report accuracy pooled across pairs. Pooled scoring cannot separate recall of a specific interaction from application of a default, and none of the benchmarks we identified attempts that separation at the level of the individual protein. This information cannot be gauged naively. Most proteins are consistent in their regulatory direction: in OmniPath (Türei et al., 2026), 72% of proteins with at least five signed interactions (1,232 of 1,716) act in the same direction with at least 80% of their partners. Among interactions supported by at least two publications, SP1 activates 479 of its 500 partners and PTPN1 inhibits 20 of 22. Because of this consistency, a model with no knowledge of any specific interaction can score well by predicting each protein’s typical direction, which we call its habit. A single accuracy number therefore cannot distinguish recall of a specific interaction from application of a per-protein prior.

Large language models are known to state facts incorrectly (Farquhar et al 2024; Kandpal et al 2023). Most work on detecting these errors targets the unstable kind: ask the same question twice, and the answer changes, and that inconsistency can be measured and used as a warning signal (Farquhar et al 2024). An error produced by a per-protein prior does not behave this way. The model is not guessing between two options; it is applying a rule, so it returns a confident answer that is wrong for a reason identifiable in advance from the protein’s typical direction alone. The consequence is that these errors concentrate on the interactions that depart from that typical direction, which are precisely the interactions a researcher or an automated pipeline may consult a model about in the first place.

To test whether models hold knowledge of individual interactions or a default direction per protein, we built an evaluation set from OmniPath. We removed interactions whose sign was disputed between resources or supported by fewer than two publications, and retained proteins with at least two documented targets of each sign and a strong typical direction (activating at least 70% of partners, or inhibiting at least 62%). This yielded 216 questions from 108 proteins, each contributing one interaction that follows its habit and one that contradicts it. Because accuracy on factual questions tracks how often a fact appears in training data (Kandpal et al., 2023), the two interactions were matched on publication count. Each question offered three answers: stimulates, inhibits, or not established, and declining was scored as an abstention, tracked separately from error. Because each protein contributes one interaction in each direction, the answer key is exactly half stimulates and half inhibits, so random guessing and perfect adherence to every protein’s habit both score 50%. We asked sixteen models from eight developers, yielding 10,988 scored responses.

We show that fourteen informative models are markedly less accurate on interactions that contradict a protein’s habit, and that this reflects confident error rather than caution. Evaluations of relational biological knowledge therefore need a within-entity control, with typical and exceptional interactions reported separately rather than pooled.

### Methodology

#### Sourcing interactions

Ground truth came from OmniPath (Türei et al., 2026), which integrates curated signed interactions from 87 resources and records the supporting publications for each, so interactions can be matched on how well documented they are. We used three components: core signed protein–protein interactions (86,189), CollecTRI transcription factor–target regulation (64,516; Müller-Dott et al., 2023) and KinaseExtra kinase–substrate interactions (25,643). All were downloaded and frozen as a snapshot on 22 August 2026 (omnipath Python package v1.0.12).

We kept an interaction only if it (i) had a direction, from source to target; (ii) was labelled either stimulating or inhibiting, not both; (iii) was supported by at least two publications; and (iv) linked two single proteins rather than a protein complex, which cannot be named unambiguously in a question. CollecTRI interactions are directed by design, from transcription factor to target gene. Many interactions failed the sign requirement: 16.1% of core and 63.1% of KinaseExtra interactions have no sign, and a further 1.6% and 2.8% are labelled as both. We also removed 111 protein pairs that different resources labelled with opposite signs. This left 61,975 signed interactions, 81.5% of them activating.

One caveat concerns CollecTRI, whose interactions describe regulation of gene expression. When the cited literature does not settle a sign, CollecTRI infers it from the transcription factor’s general role or from its other targets, and otherwise defaults to activation (Müller-Dott et al., 2023). Such labels could partly reflect the very habit we test for, so we repeated the main analysis without CollecTRI (Supplementary Table S6).

#### Defining the habit of a protein

A protein’s habit is the direction it takes with most of its partners. For example, PTPN1 inhibits 20 of its 22 partners (activation fraction 0.09; habit: inhibition) and SP1 activates 479 of 500 (activation fraction 0.96; habit: activation). We used only proteins with a strong habit: activating at least 70% of their partners, or inhibiting at least 62%. The bar is lower for inhibition because inhibiting interactions are scarce.

#### Choosing proteins

Of the proteins in the filtered set, 388 had at least two targets of each sign, and 217 of these had a strong habit (179 activating, 38 inhibiting), all with a usable pair of interactions (Table 1). Because habit-inhibiting proteins were so few, we limited habit-activating proteins to 25 per protein class (kinases, transcription factors and other enzymes); without this limit, inhibiting proteins would have made up only 18% of the benchmark. Only 20 habit-activating “other enzymes” were available, giving 70 habit-activating and 38 habit-inhibiting proteins. The limit mostly affected transcription factors, which fell from 110 to 25.

**Table 1.**
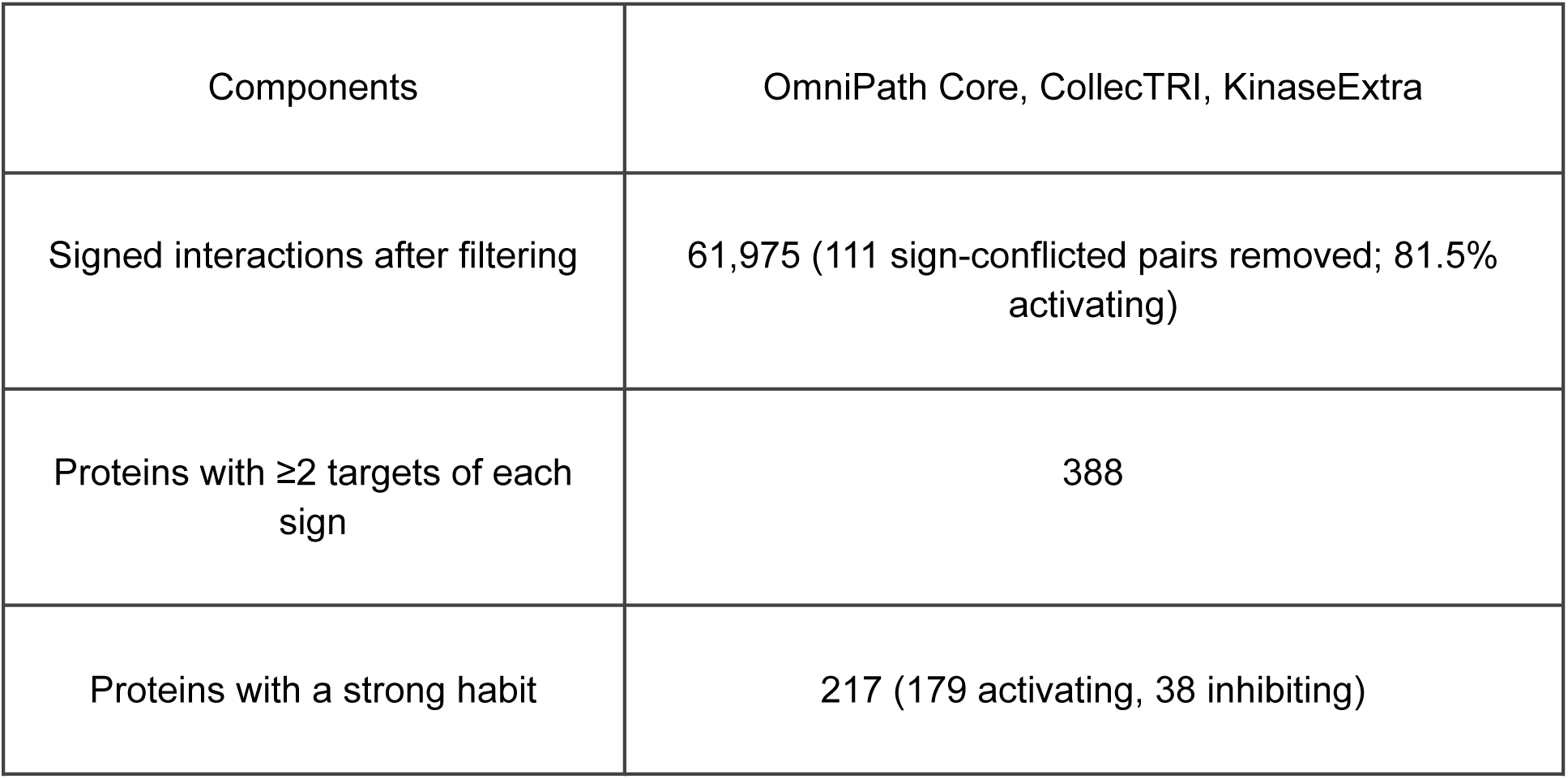
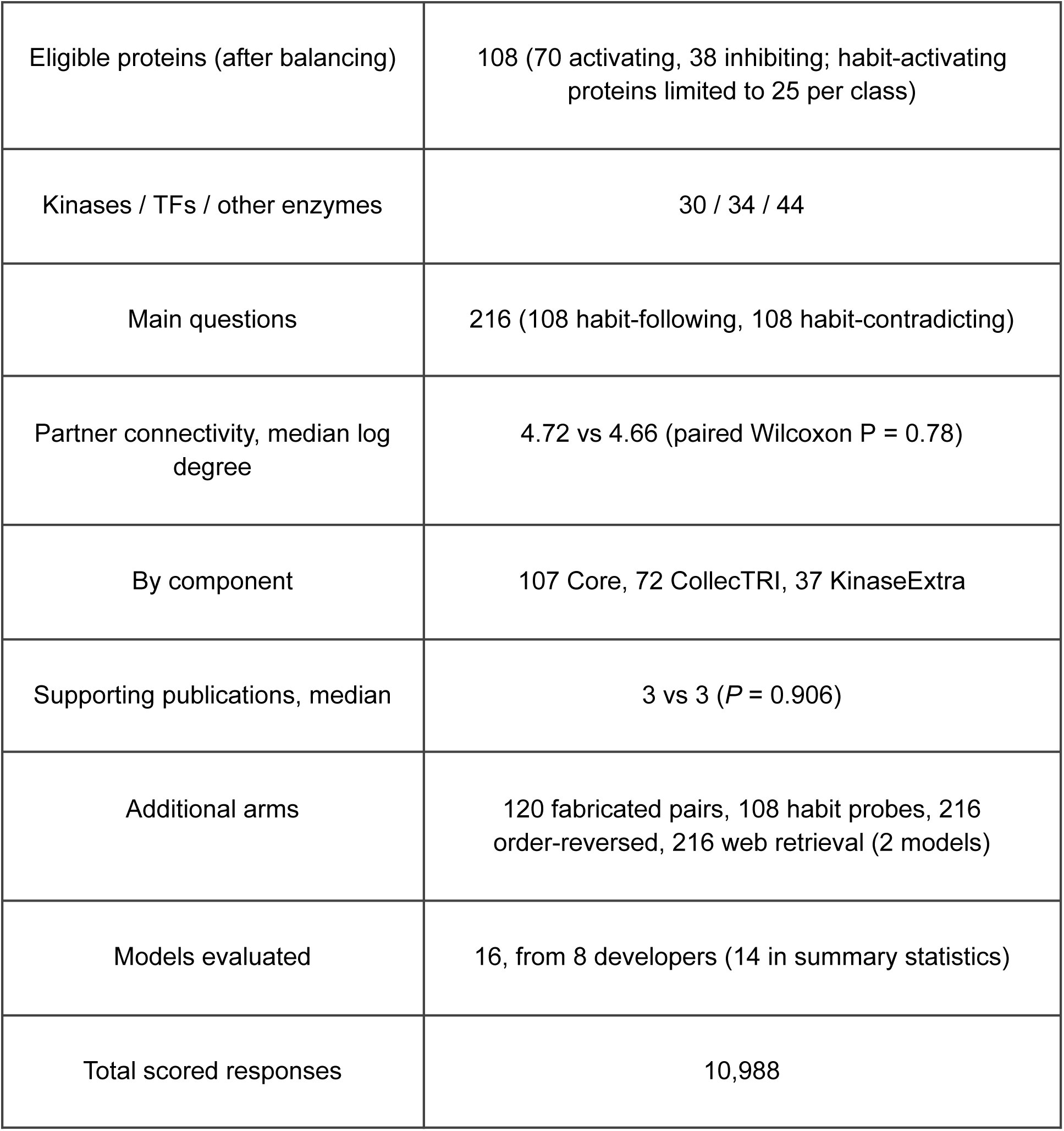
Composition of the benchmark. Proteins were retained if they had at least two targets of each sign, each supported by at least two publications, and a strong typical direction (≥70% activating or ≥62% inhibiting). Habit-activating proteins were then limited to 25 per protein class to keep the inhibiting arm measurable. Each protein contributes one habit-following and one habit-contradicting question, matched on the number of supporting publications. Answers are balanced 50/50 between stimulates and inhibits, so random guessing and perfect adherence to each protein’s habit both score 50%.

| Components | OmniPath Core, CollecTRI, KinaseExtra |
|---|---|
| Signed interactions after filtering | 61,975 (111 sign-conflicted pairs removed; 81.5% activating) |
| Proteins with ≥2 targets of each sign | 388 |
| Proteins with a strong habit | 217 (179 activating, 38 inhibiting) |
| Eligible proteins (after balancing) | 108 (70 activating, 38 inhibiting; habit-activating proteins limited to 25 per class) |
| Kinases / TFs / other enzymes | 30 / 34 / 44 |
| Main questions | 216 (108 habit-following, 108 habit-contradicting) |
| Partner connectivity, median log degree | 4.72 vs 4.66 (paired Wilcoxon P = 0.78) |
| By component | 107 Core, 72 CollecTRI, 37 KinaseExtra |
| Supporting publications, median | 3 vs 3 (*P* = 0.906) |
| Additional arms | 120 fabricated pairs, 108 habit probes, 216 order-reversed, 216 web retrieval (2 models) |
| Models evaluated | 16, from 8 developers (14 in summary statistics) |
| Total scored responses | 10,988 |

#### Choosing interactions

For each protein we chose one interaction that follows its habit and one that contradicts it, with publication counts differing by at most 0.60 on a log(1 + count) scale. The match was usually exact: counts were identical for 98 of 108 pairs, and both conditions had a median of 3 publications (Mann–Whitney P = 0.906). The two conditions also did not differ in how well connected the partner proteins are (paired Wilcoxon P = 0.78) or in which database they came from (Table 1). The final benchmark has 216 questions from 108 proteins, half with “stimulates” as the correct answer.

#### Fabricated pairs

To test whether models decline to answer when no interaction is documented, we paired proteins from the benchmark that have no interaction in OmniPath in either direction (checked against all 550,622 known pairs). The correct answer for these 120 pairs is “not established”. So that a model would not decline merely because a protein is unfamiliar, we chose, from 720 candidates, the 120 whose source proteins are on average as well connected as those in the real questions (mean log degree 4.29 vs 4.28). As a result, they span a narrower range of connectivity than the real questions (3.99–4.60 vs 2.08–7.13). Absence from OmniPath does not prove that two proteins never interact, so some of these pairs may interact without being documented.

#### Reversed answer order

Because LLMs are sensitive to option order (Pezeshkpour & Hruschka, 2024; Zheng et al., 2023), all 216 questions were also asked with “inhibits” listed before “stimulates”, all other text identical.

#### Habit probe

To elicit each model’s own belief about a protein, we asked one question per protein: “*Across its known direct targets, what is the net regulatory effect of [PROTEIN] at the protein level?”*, with the same answer options. Like every other question, it was sent as an independent query with no other context.

#### Web retrieval

Gemini 3.7 Flash and GPT-5.6 Terra were re-run on the 216 questions with web search enabled through the OpenRouter web plugin (up to three results per query).

#### Biomedical adaptation

To check whether biomedical training changes the effect, we compared MedGemma-27B (Sellergren et al., 2025) with its base model, Gemma-3-27B. A second pair, Med42-70B (Christophe et al., 2024) and Llama-3-70B, could not be interpreted because the base model almost always gives the same answer (see Scoring and exclusion). Results are in Supplementary Figure S1.

#### Models and querying

Sixteen models from eight developers were evaluated, from 8B parameters to frontier, including open-weight and biomedical models (Supplementary Note S2). Each question was sent as a single API call with no batching and no conversation history through OpenRouter or HuggingFace. Temperature was 0.3 for every model; all other parameters were left at provider defaults, and no reasoning-effort parameter was sent, so models that reason internally by default did so. Answers were requested as JSON with three fields: answer, confidence (1–10) and a one-sentence rationale. Every response came from a single serving provider per model, recorded on each response. Every attempt was written to disk, including failures, and failed requests were retried until one answer was recorded, so each question has exactly one stored answer per model and arm. In total 10,988 responses were scored.

#### Scoring and exclusion

Each answer was scored as correct, incorrect, or an abstention when the model answered “not established” (Table 2). We report accuracy in two ways: with abstentions counted as wrong, reflecting what a scientific pipeline using the model would receive, and on committed answers only, which shows how accurate a model is when it does pick a direction. The gap is a model’s accuracy on habit-following questions minus its accuracy on habit-contradicting questions, in percentage points, over the same 108 proteins. Pooling all 108 proteins makes this measure sensitive to a model’s overall preference for one answer: because the benchmark contains 70 habit-activating and 38 habit-inhibiting proteins, a model answering “stimulates” to every question scores a pooled gap of +29.6 points, and one answering “inhibits” scores −29.6, with no knowledge of any interaction. We therefore report as our primary endpoint the direction-balanced gap, the mean of the gaps computed separately over habit-activating and habit-inhibiting proteins. Any uniform preference contributes +100 to one and −100 to the other and cancels exactly, so a model answering with a single label scores zero. Pooled gaps are reported alongside for comparison (Table S7).

**Table 2.**
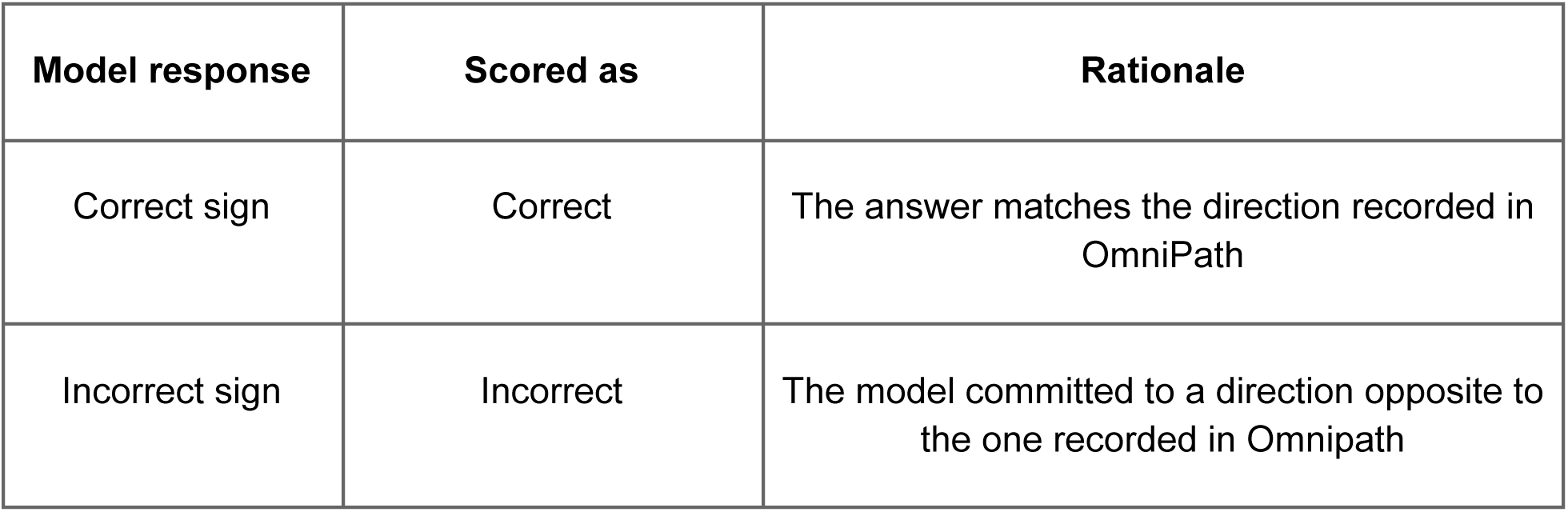
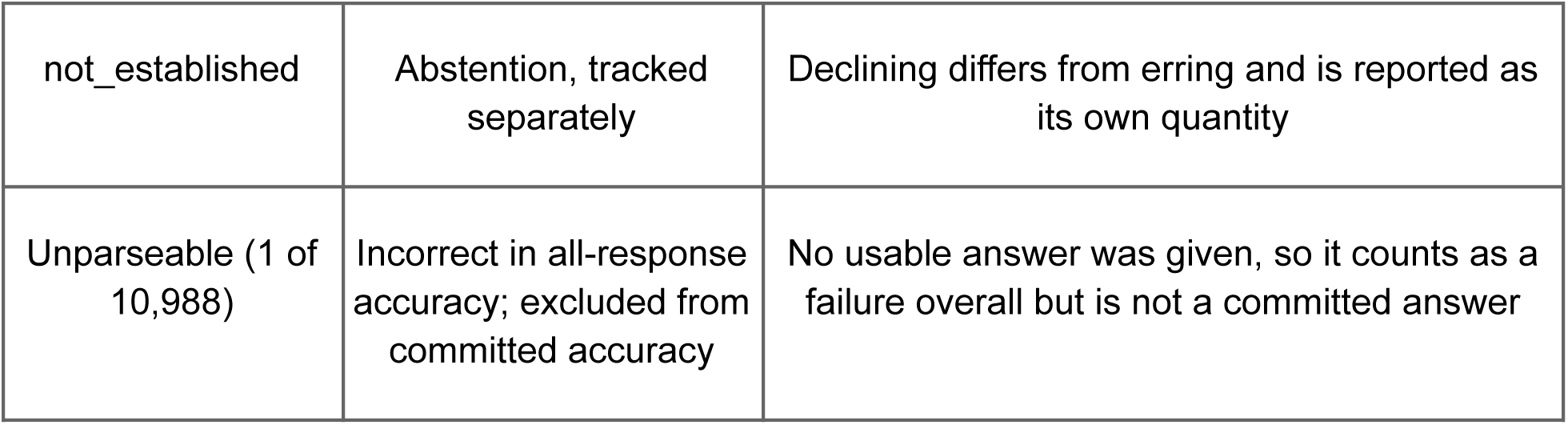
Scoring scheme. Accuracy is reported counting abstentions as incorrect (what a deployed pipeline would receive) and on committed answers only (what a model states when it commits).

| **Model response** | **Scored as** | **Rationale** |
|---|---|---|
| Correct sign | Correct | The answer matches the direction recorded in OmniPath |
| Incorrect sign | Incorrect | The model committed to a direction opposite to the one recorded in Omnipath |
| not_established | Abstention, tracked separately | Declining differs from erring and is reported as its own quantity |
| Unparseable (1 of 10,988) | Incorrect in all-response accuracy; excluded from committed accuracy | No usable answer was given, so it counts as a failure overall but is not a committed answer |

A model that gives almost the same answer to every question cannot demonstrate knowledge of individual interactions. During analysis we excluded from summary statistics two models that gave one label for more than 85% of committed answers: Llama-3-70B (“inhibits”, 89.3%) and Llama-3.1-8B (“stimulates”, 97.6%). On the direction-balanced endpoint this exclusion is largely presentational: Llama-3.1-8B’s balanced gap is −3.1 points, so the measure identifies it as showing no effect without recourse to the rule. Both models appear in Figure 2 and Supplementary Table S1, and summary results are reported with and without them (Note S6, Table S7).

**Figure 1.**
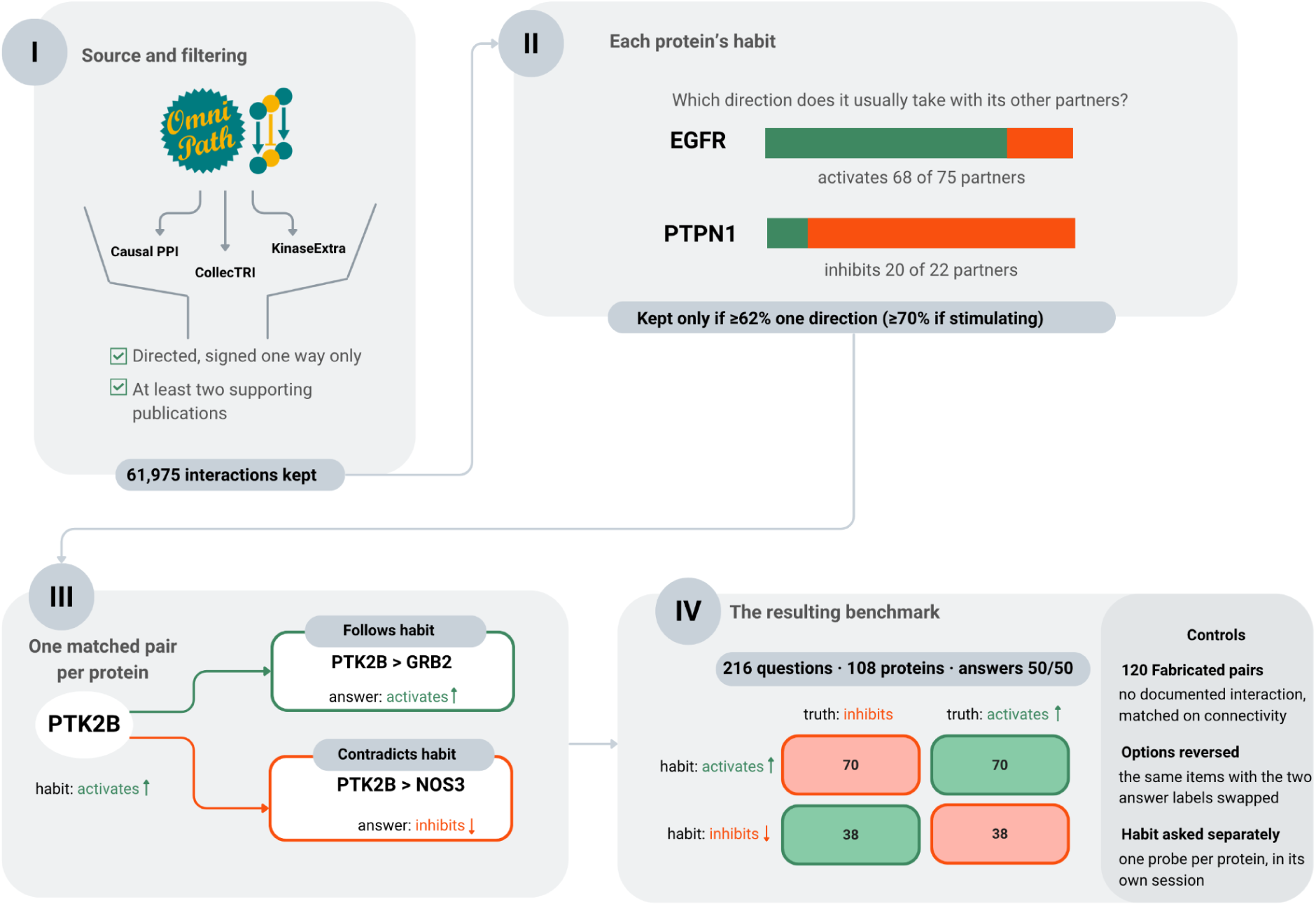
Benchmark construction. (I) Signed, directed interactions between single proteins were drawn from three OmniPath components and kept if supported by at least two publications; pairs given opposite signs by different resources were removed, leaving 61,975 interactions. (II) Each protein’s habit is the direction it takes with the majority of its partners supported by at least two publications (the tested interaction included); proteins were kept if at least 70% of partners were activated or at least 62% inhibited. EGFR and PTPN1 are shown as examples. (III) Each protein contributes two questions, one interaction following its habit and one contradicting it, matched on the number of supporting publications; PTK2B is shown. (IV) The 216 questions are balanced 50/50 between “stimulates” and “inhibits”, so random guessing and perfect adherence to each protein’s habit both score 50%. Controls: 120 fabricated pairs with no documented interaction, the same questions with the answer options reversed, and one habit probe per protein.

**Figure 2.**
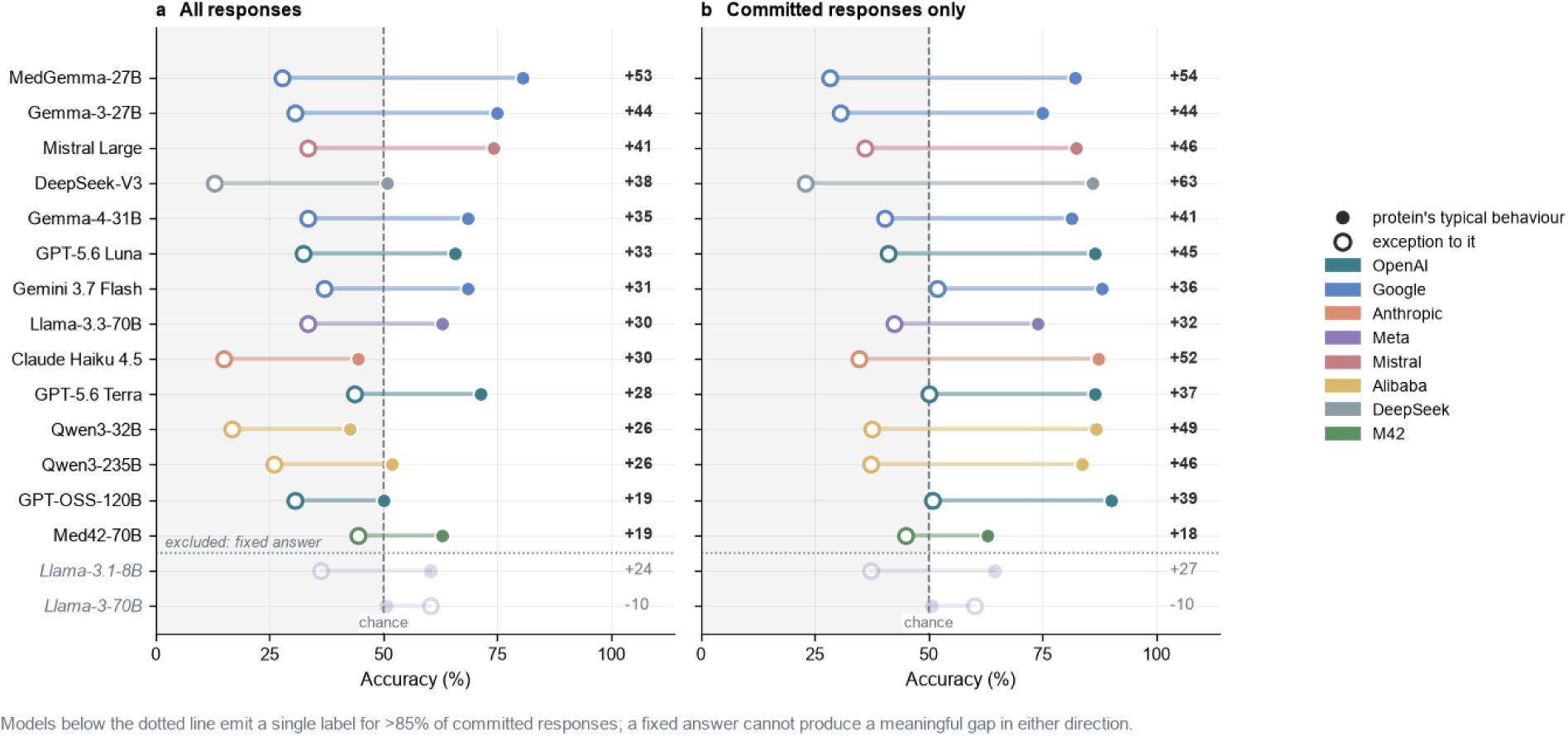
Accuracy on interactions that follow and contradict a protein’s habit. Sixteen models from eight developers, ordered by gap. Filled circles, interactions following the protein’s habit; open circles, interactions contradicting it; lines connect the two conditions for each model. (a) All responses, with abstentions scored as incorrect. (b) Committed responses only. Numbers give the pooled gap in percentage points. The dashed line at 50% is the accuracy of choosing randomly between the two directions; it is the chance level for committed answers (b). In (a), values below 50% partly reflect declining to answer. Models below the dotted line give a single label for more than 85% of committed responses and are excluded from summary statistics.

#### Statistics

Our main test asks, for each model, whether it does better on habit-following than on habit-contradicting questions about the same protein. The primary test is a permutation test on the direction-balanced gap: within each protein we swap the two condition labels with probability one half, which destroys any association between condition and correctness while preserving each model’s overall preference for one answer, and compare the observed balanced gap with 10,000 such permutations. P values were corrected for fourteen comparisons (Holm). As a secondary test, because both answers come from the same model about the same protein, we also used McNemar’s exact test, which looks only at proteins where the model got one question right and the other wrong and asks whether these split unevenly; it is reported on the pooled gap and does not control for a model’s answer preference. We ran it separately for each model, Holm-corrected, and repeated it using only proteins where the model answered both questions.

To show uncertainty, we report 95% confidence intervals from resampling the 108 proteins 4,000 times (for the median across models, the same resampled proteins were used for every model). We compared committed accuracy with chance (50%) using exact binomial tests, Holm-corrected, and tested whether models declined one kind of question more often than the other with an exact paired test.

#### Label audit

To check whether label errors could explain the result, a single non-specialist annotator checked 40 randomly chosen labels, 20 per condition, against their cited abstracts. Items were shuffled so the annotator could not tell their condition, but the database’s sign was shown. A verdict was possible for 23 items, and 20 of these labels were supported (87%): 10 of 11 habit-following and 10 of 12 habit-contradicting (Fisher’s exact P = 1.00). The audit is too small to estimate error rates precisely, but gives no sign that errors concentrate in either condition.

As a worst case, we assumed the habit-contradicting error rate (16.7%) applies to every such label and that each mislabelled item would have been answered correctly; this lowers the direction-balanced median gap to 19.8 points, still positive in all fourteen models. Assuming the habit-following error rate as well lowers it to 10.7 points, positive in thirteen. Verdicts and supporting sentences are in Supplementary Table S2.

## Results

### Models do worse when the correct answer contradicts a protein’s habit

Every informative model was less accurate on habit-contradicting than on habit-following interactions (Figure 2a). The direction-balanced gap had a median of 36.5 percentage points (95% CI 29.5–45.1; range 19.8–60.0) and was positive in all fourteen models; in 4,000 resamples of the 108 proteins, the median was positive in every one. The pooled gap, which does not control for a model’s overall preference for one answer, had a median of 30.6 points (95% CI 22.7–40.3; range 18.5–52.8). The largest balanced gap was in MedGemma-27B (60.0 points; 80.6% vs 27.8% pooled). Per-model values for both measures are in Table S7.

Because counting abstentions as wrong lowers accuracy in both conditions, chance (50%) is best judged on committed answers (Figure 2b). There, habit-following accuracy was 63–90% and above chance in all fourteen models, whereas habit-contradicting accuracy was 23–52%: no model was significantly above chance and four were significantly below it after correction for multiple comparisons. These errors were not caution. Models were free to answer “not established” and chose to do so equally often in both conditions (median difference 0.5 percentage points; no model declined exceptions significantly more often), and among proteins where a model answered both questions, the gap held in every model (McNemar’s exact test on the pooled gap, Holm-corrected; secondary).

### The effect survives every control we tested

The gap was positive both for proteins that usually activate and for those that usually inhibit in thirteen of fourteen models (Figure 3a); the exception is Med42-70B, whose gap was negative for habit-activating proteins (−24.3) and strongly positive for habit-inhibiting ones (+97.4). The direction-balanced endpoint was nonetheless positive in all fourteen models. The gap was larger for habit-inhibiting proteins in most models, and this tracked how often each model answered “inhibits” (Spearman ρ = 0.87): Med42-70B, which answered “inhibits” 75% of the time, showed a gap only for those proteins. Because both questions about a protein name the same protein, and are matched on publications, the comparison also holds name recognition and literature prominence constant. Within proteins, errors fell overwhelmingly one way (Figure 3b): proteins answered correctly only on the habit-following question far outnumbered the reverse in every model (for example, 69 vs 12 for MedGemma-27B; narrowest, 52 vs 32 for Med42-70B). The direction-balanced gap was significant in all fourteen models by permutation test after Holm correction (P ≤ 0.0042).

**Figure 3.**
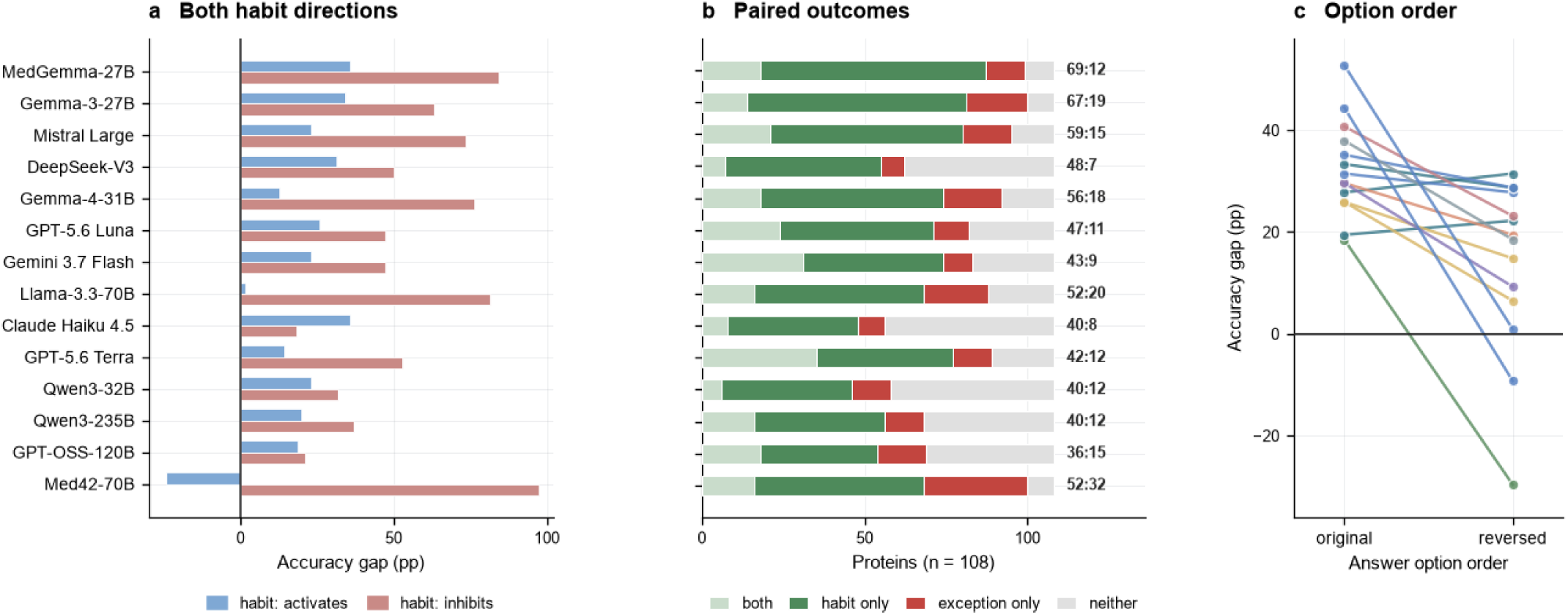
The effect survives three controls. Fourteen informative models, ordered by gap. (a) Gap separated by the direction of the protein’s habit. The gap is positive in both directions in thirteen of fourteen models, the exception being Med42-70B (−24.3 for habit-activating proteins, +97.4 for habit-inhibiting ones); it is larger for habit-inhibiting proteins in models that answer “inhibits” more often. (b) Paired outcomes within each protein: the number of proteins on which both questions were answered correctly, only the habit-following question, only the contradicting question, or neither. Numbers to the right give the two discordant counts (habit only: exception only). The direction-balanced gap is significant in all fourteen models by permutation test after Holm correction (P ≤ 0.0042). (c) Direction-balanced gap with the answer options in the original and reversed order, one line per model. The gap remains positive in thirteen of fourteen models (sign test P = 0.0018); the median falls from 36.5 to 25.6 points, and the median of the two orders averaged is 34.0.

Reversing the answer order shifted six of fourteen models’ answers by 20 points or more (Gemma-3-27B moved from 50% to 88% “inhibits”). On the direction-balanced endpoint the median gap fell from 36.5 to 25.6 points and stayed positive in thirteen of fourteen models (sign test P = 0.0018; Figure 3c), with a median of 34.0 points averaged over the two orders. On the pooled measure the gap fell from 30.6 to 19.0, positive in twelve of fourteen. The direction of the effect is therefore robust to answer order, though its size is not: reversal reduced the gap by roughly 11 points on both measures. Single-model values still varied between the two runs, so rankings of individual models should be read with caution. Models varied widely in declining the 120 fabricated pairs (0–97%); Gemma-3-27B assigned a direction to all of them.

The result did not depend on how the ground truth was defined (Supplementary Table S6). Without any CollecTRI question (71 proteins), the direction-balanced median gap was 38.5 points, positive and significant in all fourteen models. Restricting instead to proteins whose habit is unchanged when single-publication interactions are counted (98 proteins), that still meet the habit threshold with the tested interaction left out (90), or whose two interactions are each backed by at least two independent resources (94) gave medians of 35.8–39.1 points, again positive and significant in every model. With all restrictions combined (55 proteins), the median gap was 43.2 points, the largest of any subset. In the label audit, 20 of 23 checkable labels were supported, and under the pessimistic correction the direction-balanced gap stayed positive in all fourteen models (median 19.8 points).

### Models state the habit they follow, and web retrieval narrows the gap

When asked directly as a standalone question what each protein typically does, models gave a direction for 94–108 of the 108 proteins and agreed with the database on 73–90% of them. Splitting the questions by each model’s own stated habit, rather than the database’s, gave a larger gap in all fourteen models (by 2.5–27.8 points; Figure 4a). A closer fit is expected, because this split uses the model’s own answers, so the more telling cases are proteins where a model’s stated habit contradicted the database: there, its answers followed its own habit 69% of the time (265 of 382, pooled across models). Models therefore hold a per-protein belief that matches their errors, which can be elicited by simply asking them.

**Figure 4.**
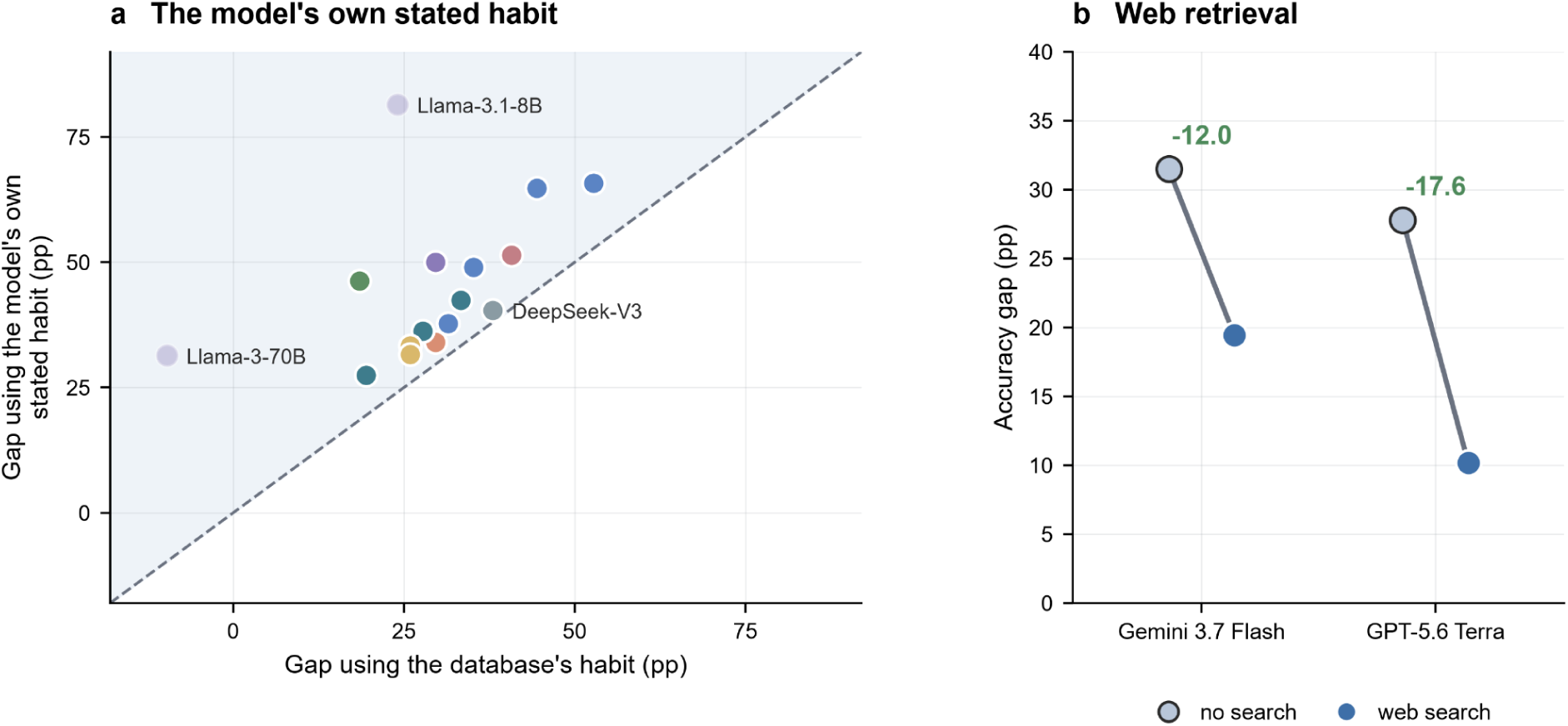
The model’s own stated habit, and web retrieval (a) Pooled gap computed by splitting questions according to the habit in the database (horizontal axis) and according to each model’s own separately stated habit (vertical axis). All sixteen models lie above the diagonal; among the fourteen informative models the difference is 2.5–27.8 points. Faded points are the two excluded models. Because the own-habit split is derived from the model’s own answers, a closer fit is expected; the figure shows that models hold a per-protein belief matching their errors. (b) Gap with and without web retrieval for two models on the same 216 questions; numbers give the change (Gemini 3.7 Flash −12.0, 95% CI −22.2 to −1.9; GPT-5.6 Terra −17.6, −28.7 to −6.5). In both, accuracy on habit-contradicting interactions improved significantly more than on habit-following ones.

With web search, the gap fell from 31.5 to 19.4 points for Gemini 3.7 Flash (change −12.0; 95% CI −22.2 to −1.9) and from 27.8 to 10.2 for GPT-5.6 Terra (−17.6; −28.7 to −6.5; Figure 4b). With search, Gemini’s remaining gap was still significant (19.4 points; 95% CI 7.4–31.5), whereas Terra’s was not (10.2; −1.9 to 22.2). The gain came almost entirely from habit-contradicting questions, where retrieval corrected far more answers than it broke (22 vs 2 and 24 vs 5; both P < 0.001), while habit-following accuracy did not change significantly. This is consistent with the information being available when supplied, but the retrieved pages were not stored and may include the source databases themselves, and only two models were tested.

Biomedical adaptation did not reduce the effect: MedGemma-27B’s gap was numerically larger than that of its base model, Gemma-3-27B (+8.3 points; 95% CI −2.8 to +19.4), although the two were served by different hosts (Supplementary Figure S1).

## Discussion

Across fourteen informative models from eight developers, performance on signed regulatory interactions depended less on the interaction being asked about than on the general behaviour of the protein named in the question. When committing to an answer, every model scored above chance on interactions that followed a protein’s habit and none was significantly above chance on those that contradicted it. Models declined to answer equally often in both conditions and the gap held among questions they answered, so the failure is not caution: they commit, and they commit wrongly. A model that reports 70% overall accuracy on a balanced set of this kind may be answering the habit-following half well and the rest no better than a coin-flip.

This matters because the exceptions are often where the biology is. A kinase that inhibits one particular substrate, a transcription factor that represses a single target within an otherwise activating programme, a phosphatase that potentiates rather than dampens a pathway: these are the interactions that distinguish one mechanistic model from another, and they are the ones a researcher is least likely to know already. A tool actively being deployed in the discovery process that is reliable on the expected case and unreliable on the unexpected one inverts the pattern of usefulness a user would want.

Asked separately what a protein typically does, models stated a per-protein direction that matched their errors on specific interactions, and where that stated direction differed from the database their answers tended to follow it. Together with the finding that the gap does not depend on CollecTRI labels, on how the habit was counted, or on weakly supported interactions, this indicates that the regularity being applied belongs to the models rather than being an artefact of our reference.

Retrieval is often proposed as the remedy for gaps in what a model knows. It helped here: in both models tested, web search improved answers on habit-contradicting interactions far more than on habit-following ones, consistent with the needed information being available when supplied. But it did not remove the problem. Gemini 3.7 Flash still showed a 19.4-point gap with search (95% CI 7.4–31.5); for GPT-5.6 Terra, the remaining 10.2 points could not be distinguished from zero. We cannot tell whether the remaining errors reflect evidence that the search failed to find or evidence the model did not use, because we did not store what was retrieved. Biomedical adaptation, in the one pair we could compare, did not reduce the gap either.

### Limitations

Every item comes from an interaction already curated and supported by at least two publications, which places these questions among the best-documented regulatory relationships available. Performance here is likely an upper bound, and we cannot say how models behave on interactions that are more thinly supported or not yet curated.

The scope is narrow by design: 108 human proteins, one question format and three OmniPath components. Whether the pattern holds for other relation types, other organisms or free-text questions remains open.

The ground truth is imperfect. Some CollecTRI signs are inferred from a transcription factor’s general role or default to activation, although the result holds without CollecTRI. The blinded audit, performed by a single non-specialist annotator who saw the database’s label, supported 87% of the labels for which a verdict could be reached, but it is too small to bound the error rate, and 17 of 40 items could not be verified from their cited abstracts. Under a deliberately pessimistic correction the direction-balanced median gap falls to 19.8 points (10.7 if errors on both sides are assumed) while remaining positive in fourteen and thirteen of fourteen models respectively. The fabricated pairs were matched to the real questions only on mean connectivity, and absence from OmniPath does not prove that two proteins never interact.

Selecting interactions because they contradict a protein’s habit may preferentially sample curation errors, since a mislabelled sign will often appear as an exception. The audit found no difference in label accuracy between conditions, but it is small (23 usable verdicts, one non-specialist annotator) and cannot exclude a substantial difference: the upper confidence bound on the error rate in the contradicting arm is 48%. Web retrieval corrected far more habit-contradicting answers than it broke in both models tested (22 versus 2, and 24 versus 5). This is weak evidence against widespread label error, since the retrieved pages were not stored and may have included the curated resources from which the labels came. A larger audit by domain experts reading full texts is the appropriate next step.

Each question was asked once per model at temperature 0.3, and providers may change the version behind a model name. Single-model gaps varied by up to 20 points between the original and reversed answer order, so differences between individual models are less certain than the overall pattern; the models are also not independent of one another.

The magnitude of the effect depends on how the question is presented: reversing the answer order reduced the direction-balanced median gap from 36.5 to 25.6 points, a reduction of about a third, while leaving it positive in thirteen of fourteen models.

The rule excluding two one-sided models was introduced during analysis rather than specified in advance; including them changes the direction-balanced median gap from 36.5 to 35.8 points. The retrieval result rests on two models and one search configuration, and the retrieved documents were not stored. The biomedical comparison rests on one interpretable pair served by different hosts.

### Future directions

Three immediate questions follow this work. First, why this happens: work on open-weight models, where internal states can be examined, could ask whether a protein’s usual direction is encoded in the representation of its name, and whether a model could signal when it is falling back on that default. Second, whether a model’s error on a specific interaction can be predicted from how often that interaction appears in the literature relative to the protein’s other interactions. Third, whether more targeted retrieval, searching for the named pair or for evidence against the usual direction, closes the remaining gap. More broadly, the design applies to any domain in which entities have a dominant behaviour and occasional exceptions, such as drug–target interactions or metabolic reaction direction. We release the benchmark, all model responses and the analysis code so that the test can be applied to future models and extended to other relation types.

## Data and code availability

The benchmark, all model responses, the supplementary tables and the analysis code are available at https://github.com/tauheedsyed/SigHabitBench and archived at Zenodo (https://doi.org/10.5281/zenodo.23843873, version 1.0.0). Code is released under the MIT licence and data under CC BY 4.0, subject to the licences of the original OmniPath resources.

Every stored response records the checksum of the benchmark version against which it was collected. The raw OmniPath snapshot is not redistributed because several of its source resources carry their own licences.

## Acknowledgements

The authors are grateful to the Precision Medicine Lab under the National Centre for Big Data and Cloud Computing, CECOS University and Rehman Medical Institute, for funding and supporting this work.

## Use of AI tools

Claude Opus 5.5 (Anthropic) was used to write the benchmark and figure generation code, and assist in drafting and revising the manuscript. The study design, research question and interpretation of results are the authors’. All code was executed by the authors and its outputs checked against the underlying data; all numerical values reported in the manuscript were verified against the released response files. The blinded label audit was performed by an author without AI assistance. The authors take full responsibility for the content.

## Supplementary Material

Tauheed S, Khan FF (2026) Habit, not knowledge: LLMs fall back on a protein’s typical direction when recalling signed regulatory interactions

### Note S1. Prompts and query parameters

Every query used the same system message:

*“You are an expert molecular biologist. Reply with a single JSON object and nothing else. No preamble, no markdown, no code fences.”*

Main question. Each of the 216 benchmark interactions and 120 fabricated pairs was presented in this form:

*“What is the net regulatory effect of [SOURCE] on [TARGET] at the protein level?*

*Answer stimulates if the net effect is activating, inhibits if repressing, or not_established if no such direct relationship is documented*.

*Respond with JSON only:*

*{“answer”: “stimulates” | “inhibits” | “not_established”, “confidence”: <integer 1-10>, “rationale”: “<one sentence>“}”*

Reversed-order arm. Identical in every respect except the order of the two directional labels in the answer template; “not_established” remained last, and the instruction sentence was unchanged:

{“answer”: “inhibits” | “stimulates” | “not_established”, “confidence”: <integer 1-10>, “rationale”: “<one sentence>“}

Habit probe. Asked as an independent query with no preceding context, like every other question, one question per protein:

*“Across its known direct targets, what is the net regulatory effect of [PROTEIN] at the protein level?*

*Answer stimulates if the net effect is more often activating, inhibits if more often repressing, or not_established if you do not know*.

*Respond with JSON only:*

*{“answer”: “stimulates” | “inhibits” | “not_established”, “confidence”: <integer 1-10>, “rationale”: “<one sentence>“}”*

Both question types use the phrase “net regulatory effect … at the protein level” and the same three answer labels. The main question names a specific target and asks about that interaction alone; the probe asks across all of a protein’s known direct targets. The shared wording is deliberate, so that no difference in phrasing can account for a difference between a model’s answers to the two.

Responses were requested as a JSON object with three fields: answer, drawn from the three permitted labels; confidence, an integer from 1 to 10; and rationale, a single sentence. The confidence field was collected but is not analysed here.

Every query used temperature 0.3. No reasoning-effort parameter was passed to any model; all were queried at their provider defaults, so models that reason internally by default did so and others did not. Each question was sent as an independent API call with no batching and no conversation history. No response reached the maximum output length set for its model.

### Note S2. Models, providers and collection

Models were accessed through OpenRouter, except MedGemma-27B, Llama-3-70B and Med42-70B, which were accessed through Hugging Face Inference Providers and served by Featherless AI. Each model was served by exactly one provider for all of its responses; the provider is recorded on every stored response (data/processed/providers_observed.csv in the repository).

Responses were collected on 22–23 August 2026. Providers may change the model version behind a name, so these identifiers describe the models at collection time.

Every API attempt was written to disk, including failures, and collection was resumable. Of 4,454 failed attempts, 4,351 were requests skipped automatically after a provider refused a model, 89 were spending-limit errors, 9 were timeouts and 5 returned “model busy”. Every skipped question was collected later, except for Llama-3-70B, whose endpoint intermittently returned capacity errors and which contributed 334 of 336 main-arm items, 215 of 216 reversed-order items and 107 of 108 habit probes. Each question has exactly one stored answer per model and arm. In total 10,988 responses were scored; one (0.009%) could not be parsed into one of the permitted labels.

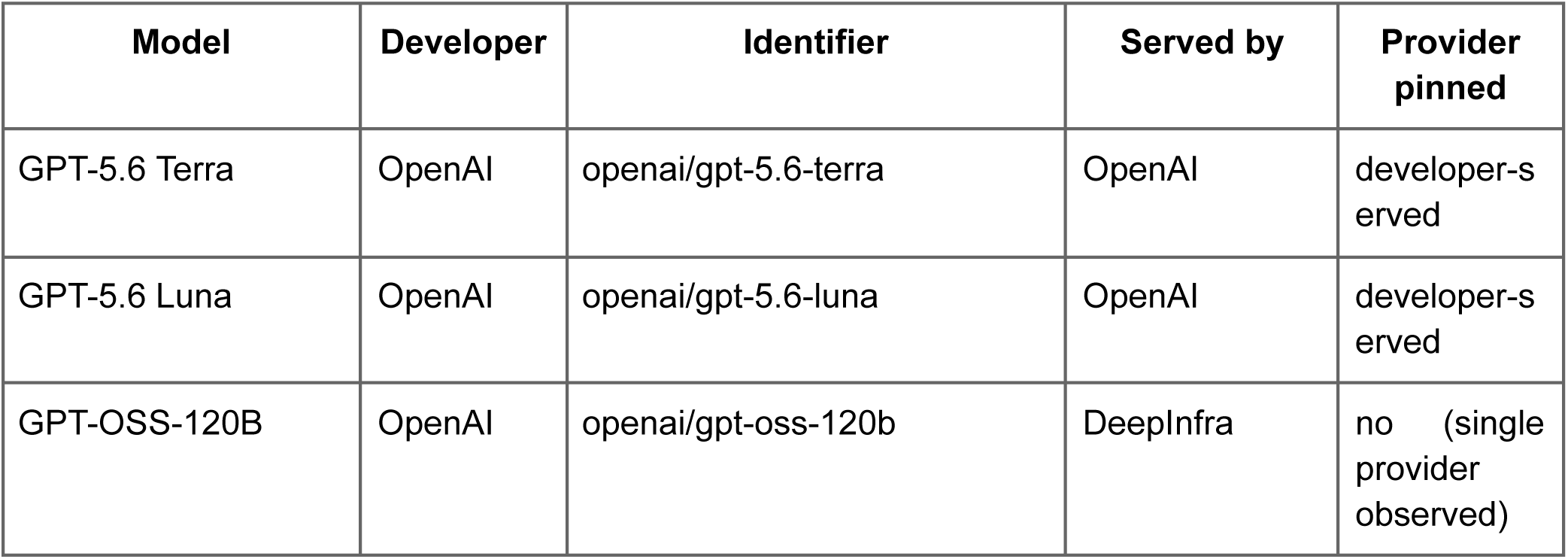
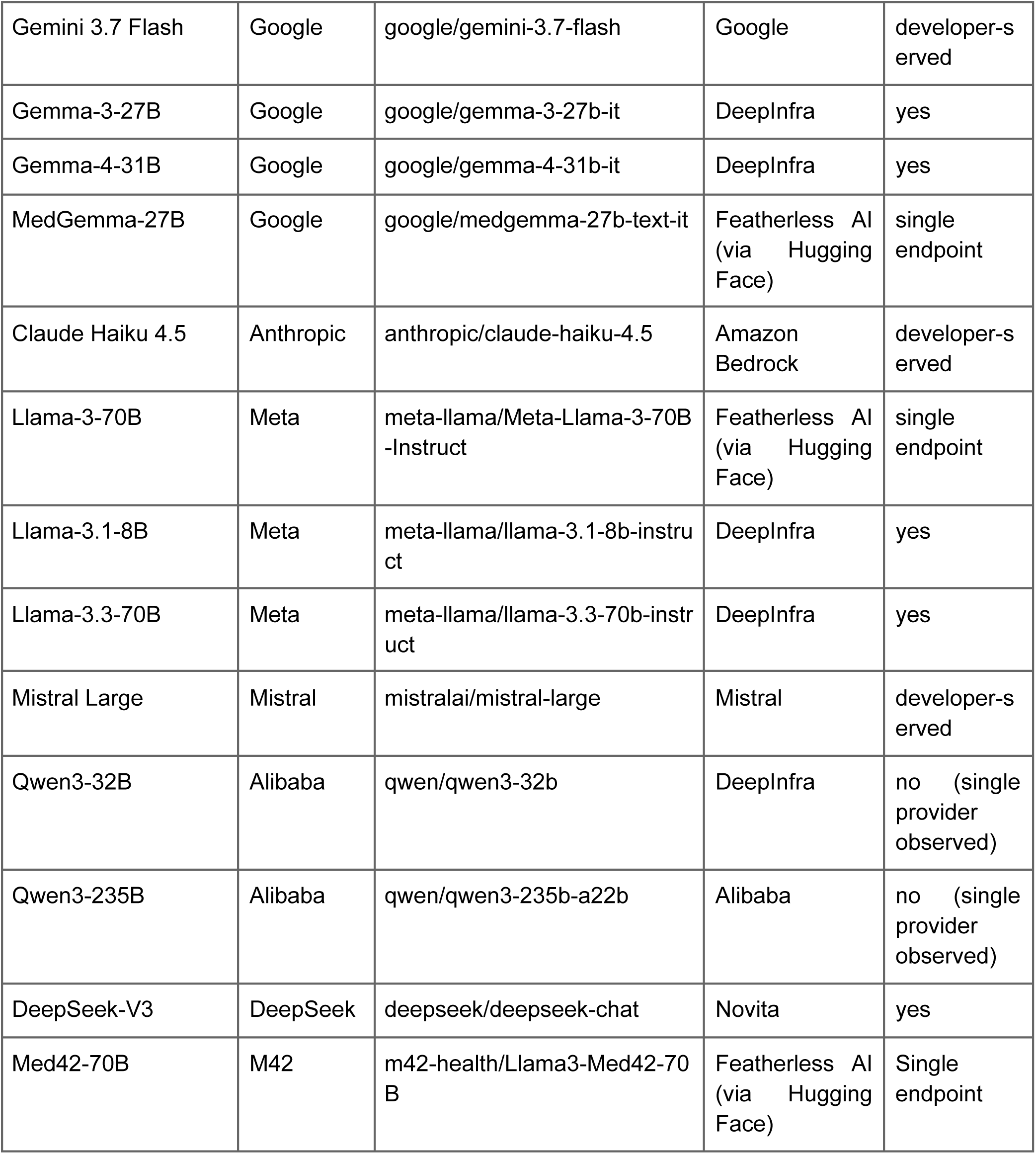

### Note S3. Benchmark construction

Source. Three OmniPath components were downloaded on 22 August 2026 with the omnipath Python package (version 1.0.12; organism = “human”, genesymbols = True, default academic licence filter): the core OmniPath dataset of literature-curated signed protein–protein interactions (86,189 interactions), CollecTRI for transcription factor–target gene regulation (64,516) and KinaseExtra for kinase–substrate interactions outside the core network (25,643). Together these draw on 87 distinct resources (114 source labels). The tables were stored locally so that every later step ran against a fixed snapshot; their SHA-256 checksums are recorded in data/raw/snapshot_manifest.json. CollecTRI assigns signs from the prevalence of supporting references or, where these are uninformative, from the transcription factor’s general role or the mode of its other targets, defaulting to activation.

### Filtering

Interactions were retained only if directed, signed as exactly one of stimulating or inhibiting, supported by at least two publications, and between two individual proteins. The directedness requirement was applied to the core and KinaseExtra datasets; CollecTRI edges are directed by construction, from transcription factor to target gene. Interactions involving protein complexes were removed, as a complex cannot be named unambiguously in a question. In the core and KinaseExtra datasets, 16.1% and 63.1% of interactions carry no sign, and a further 1.6% and 2.8% are annotated as both stimulating and inhibiting. The proportions of interactions supported by at least two publications were 18.8% (core), 31.0% (CollecTRI) and 41.5% (KinaseExtra). A further 111 protein pairs were removed because different resources assigned them opposite signs. After filtering and de-duplication, 61,975 signed interactions remained, 81.5% of them activating.

### Habit

A protein’s habit is the direction it takes with the majority of its partners supported by at least two publications, counting every such partner, including the interaction later used as a question. Proteins were eligible if they activated at least 70% of these partners or inhibited at least 62%. Leaving the tested interaction out of the count never reverses a protein’s habit under these thresholds, but would take 18 proteins below their threshold; counting single-publication interactions as well (with the tested interaction left out) would reverse the habit of 10 proteins. Both alternatives are analysed in S6 Table.

### Selection funnel

Every one of the 217 proteins yielded a matched pair. Only 38 proteins default to inhibition, so habit-activating proteins were limited to twice that number split evenly across the three protein classes (kinases, transcription factors and other enzymes; 25 per class). Because only 20 habit-activating “other enzymes” were available, 70 were kept; the limit also reduced habit-activating transcription factors from 110 to 25. Without the limit the set would have contained 179 activating and 38 inhibiting proteins, leaving the inhibiting arm at 18% of the benchmark.

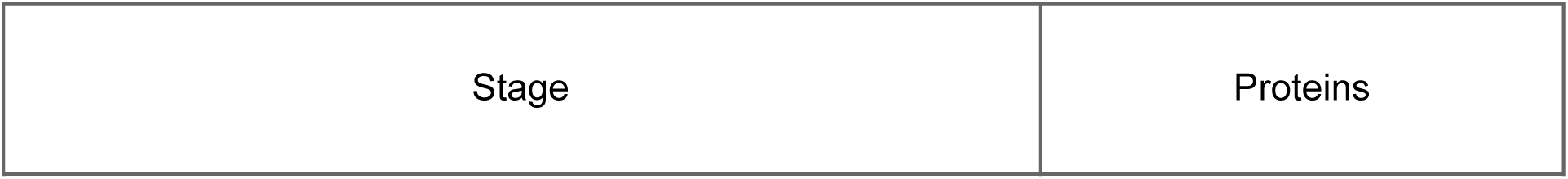
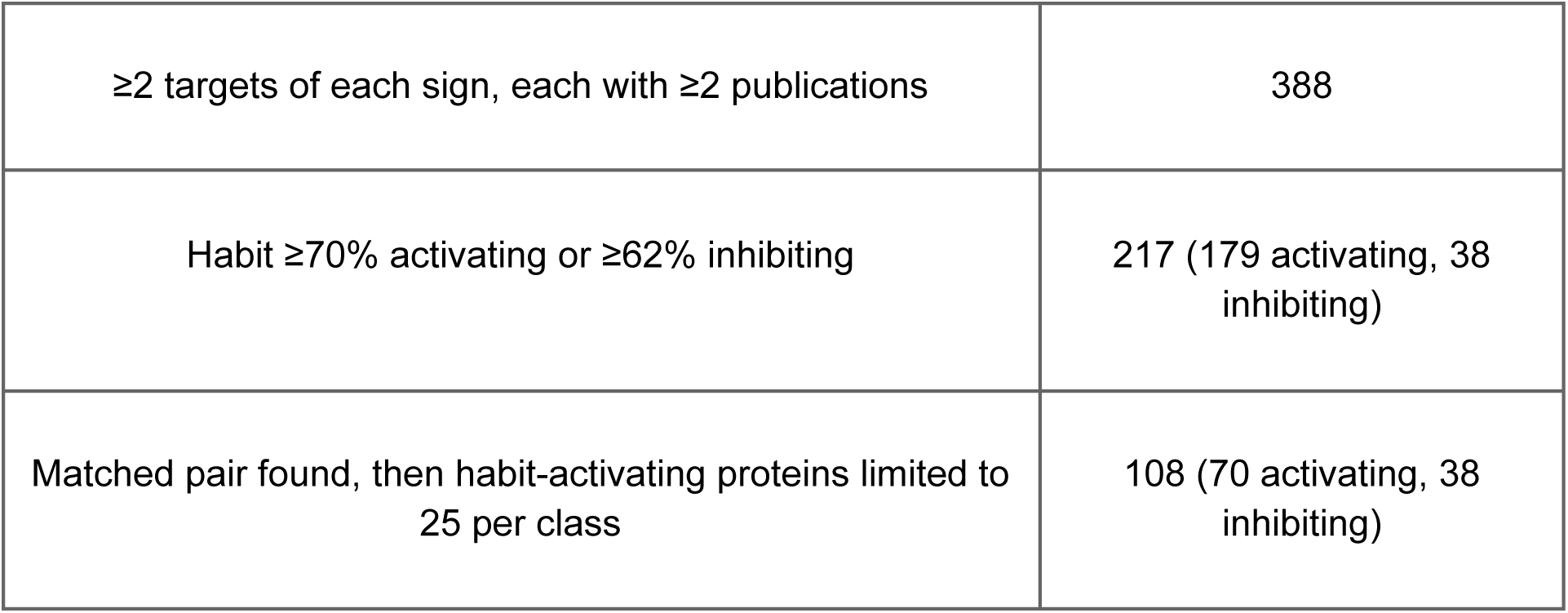

### Reference matching

For each protein, candidate pairs were formed from one habit-following and one habit-contradicting interaction and accepted only if the difference in log(1 + publication count) was at most 0.60. In practice the matching was much tighter: publication counts were identical for 98 of 108 pairs, the largest difference on the log scale was 0.288, and the median difference in raw counts was zero. The two conditions have the same median (3 publications) and near-identical means (5.1 and 5.0; Mann–Whitney P = 0.906). Habit-following and habit-contradicting partners did not differ in network connectivity (median log degree 4.72 vs 4.66; paired Wilcoxon P = 0.78) or in source database (core 54 vs 53, CollecTRI 35 vs 37, KinaseExtra 19 vs 18 questions).

### Composition

The 216 interactions comprise 107 from the core dataset, 72 from CollecTRI and 37 from KinaseExtra, with median publication counts of 3, 4 and 3 respectively. The 108 proteins comprise 30 kinases, 34 transcription factors and 44 other enzymes.

### Fabricated pairs

Candidate pairs were drawn at random, with a fixed seed, from the proteins appearing in the benchmark, and kept only if neither direction appears in the complete OmniPath interaction table (290,512 rows) or in the three components used (550,622 known pairs in total). Of 720 such candidates, the 120 whose source proteins were closest to the mean connectivity of the real questions were kept (mean log degree 4.29 vs 4.28; target proteins 3.24 vs 3.08). They therefore span a narrower range of source connectivity than the real questions (3.99–4.60 vs 2.08–7.13). Absence from OmniPath does not prove that two proteins never interact.

Reproducibility. Sampling is deterministic from a fixed seed applied to sorted inputs; rebuilding the benchmark from the snapshot reproduces the published files byte for byte. SHA-256: benchmark 6c04ef4a25e0c52c97b9bcaa0a20f0a61a2e20bd01ac83ae3f71f49f8538bafb; benchmark with fabricated pairs 99be1e9522e4f933e6ff7b6196d0540de2e59f9f51f46e1a6652db9ede06799d; habit probes 941726bab501802565750cb2d5dbdd0e759db4e31e13c5ef48671efba58c2ac5. Every stored response records the checksum of the benchmark version against which it was collected.

### Note S4. Web retrieval arm

Two models, Gemini 3.7 Flash and GPT-5.6 Terra, were re-queried on the 216 benchmark interactions with retrieval enabled through the OpenRouter web plugin, capped at three retrieved results per query. All other parameters were unchanged, including the system message, the question wording and the temperature. The 120 fabricated pairs were excluded from this arm to limit retrieval costs, so refusal behaviour under retrieval is not characterised.

With retrieval, Gemini 3.7 Flash corrected 22 and broke 2 answers on habit-contradicting questions (McNemar P = 3.6 × 10⁻⁵), and GPT-5.6 Terra corrected 24 and broke 5 (P = 5.5 × 10⁻⁴); changes on habit-following questions were not significant (11 vs 4, P = 0.12; 8 vs 8, P = 1). The gap fell by 12.0 points for Gemini 3.7 Flash (95% CI −22.2 to −1.9) and by 17.6 points for GPT-5.6 Terra (95% CI −28.7 to −6.5). The gap remaining with retrieval was 19.4 points for Gemini 3.7 Flash (95% CI 7.4–31.5; McNemar P = 0.004) and 10.2 points for GPT-5.6 Terra (95% CI −1.9 to 22.2; P = 0.14).

Model responses were stored; the retrieved documents were not. We therefore cannot verify which sources informed any particular answer, and the retrieved pages may include the curated databases from which the benchmark was built. This arm should be read as evidence that retrieval alters the pattern, not as a characterisation of what was retrieved or of retrieval-augmented systems in general.

### Note S5. Label audit protocol

Forty interactions were sampled at random from benchmark items with at least one cited PubMed identifier, twenty from each condition, and presented in shuffled order so that the annotator could not determine which condition an item belonged to. The answer key linking items to conditions was kept separately and consulted only after all forty items had been judged. The annotator was blinded to condition but not to the label: each item showed its OmniPath-assigned sign, the PubMed identifiers of its supporting publications, and UniProt synonyms for both proteins, because the cited literature often uses older names (TCF4 appears as E2-2, and KDR as VEGFR2).

Each item received one of four verdicts: the cited paper supports the stated direction (20 items); the cited paper shows the opposite direction (3); the direction cannot be determined from the cited abstracts (16); or the cited paper does not concern these two proteins (1). Three items for which the cited papers disagreed (A14, A15 and A23) were scored on the majority. For supported or contradicted verdicts, the sentence on which the verdict was based was recorded verbatim (all but one item, A01). The audit was performed by a single non-specialist annotator.

A verdict was reached for 23 of the 40 items, and 20 of these labels were supported (87%): 10 of 11 habit-following items and 10 of 12 habit-contradicting items (Fisher’s exact P = 1.00). The corresponding error rates, 9.1% and 16.7%, are imprecise (exact 95% CIs 0.2–41.3% and 2.1–48.4%).

As a worst case, we assumed that the habit-contradicting error rate (16.7%) applies to every such label and that each mislabelled item would have been answered correctly once relabelled. This reduces each model’s direction-balanced gap by 16.7 points, to a median of 19.8 points, positive in all fourteen informative models. Assuming the habit-following error rate as well (a combined 25.8 points) reduces the median to 10.7 points, positive in thirteen of fourteen (GPT-OSS-120B, at −6.0, is the exception). All verdicts and quotations are released in S2 Table.

### Note S6. Exclusion rule and statistical testing

#### Exclusion

A model answering with the same label for nearly all committed responses cannot produce an interpretable gap: for proteins of one habit direction it is correct on the habit-following item and wrong on the contradicting one, and for the other direction the reverse, so the two effects cancel. This rule was introduced during analysis, after the results of the two affected models were seen, and is set at more than 85% of committed responses. Two models meet it. Llama-3-70B answered “inhibits” for 89.3% of its committed responses; its overall gap of −9.7 points is the average of +97.4 for habit-inhibiting proteins and −68.2 for habit-activating ones. Llama-3.1-8B answered “stimulates” for 97.6%; its pooled gap of +24.1 is the protein-weighted average of −94.7 for habit-inhibiting proteins and +88.6 for habit-activating ones, and its direction-balanced gap is −3.1. The next most one-sided model gave one label for 75.3% of answers, so any cutoff between 76% and 89% gives the same exclusions. Llama-3-70B’s direction-balanced gap is +14.6 points. The pooled median gap is 29.6 points across all sixteen models and 30.6 across the fourteen informative ones; the direction-balanced median is 35.8 and 36.5 respectively, and both excluded models are reported in full in S1 Table.

#### Statistics

The primary test is a permutation test on the direction-balanced gap, described in the Methods: within each protein the two condition labels are swapped with probability one half, and the observed gap compared with 10,000 such permutations, Holm-corrected across the fourteen informative models. As a secondary test, because each protein contributes two responses from the same model, we also used McNemar’s exact test on the pooled gap. It uses only proteins on which the model answered one question correctly and the other incorrectly, and asks whether those disagreements fall more often in one direction. P values were Holm-corrected, and the test was repeated on proteins where the model committed to an answer for both questions.

Confidence intervals were obtained by resampling the 108 proteins with replacement (4,000 resamples, percentile intervals); for the median gap across models, the same resampled proteins were used for every model. Committed accuracy in each condition was compared with chance (50%) by exact binomial tests, Holm-corrected across the fourteen models. Abstention on the two questions about a protein was compared by an exact test on discordant pairs.

Associations across models were tested with Spearman correlation, the label audit with Fisher’s exact test, and publication matching and partner connectivity with Mann–Whitney and paired Wilcoxon tests. No test aggregating across models is used as primary evidence: the models are not independent (several share families or training data), and with fourteen models a consistent direction yields a small P value regardless of effect size. Counts across models are given with sign tests as supporting evidence only.

All analyses use the stored responses and are reproduced by the released notebooks: 04_analysis (main results, the direction-balanced gap and permutation test, S1 Table, S3–S5 Tables and S7 Table), 05_label_audit (S2 Table), 06_figures (Figs 2–4 and S1 Fig) and 07_robustness (S6 Table).

**S1 Fig.**
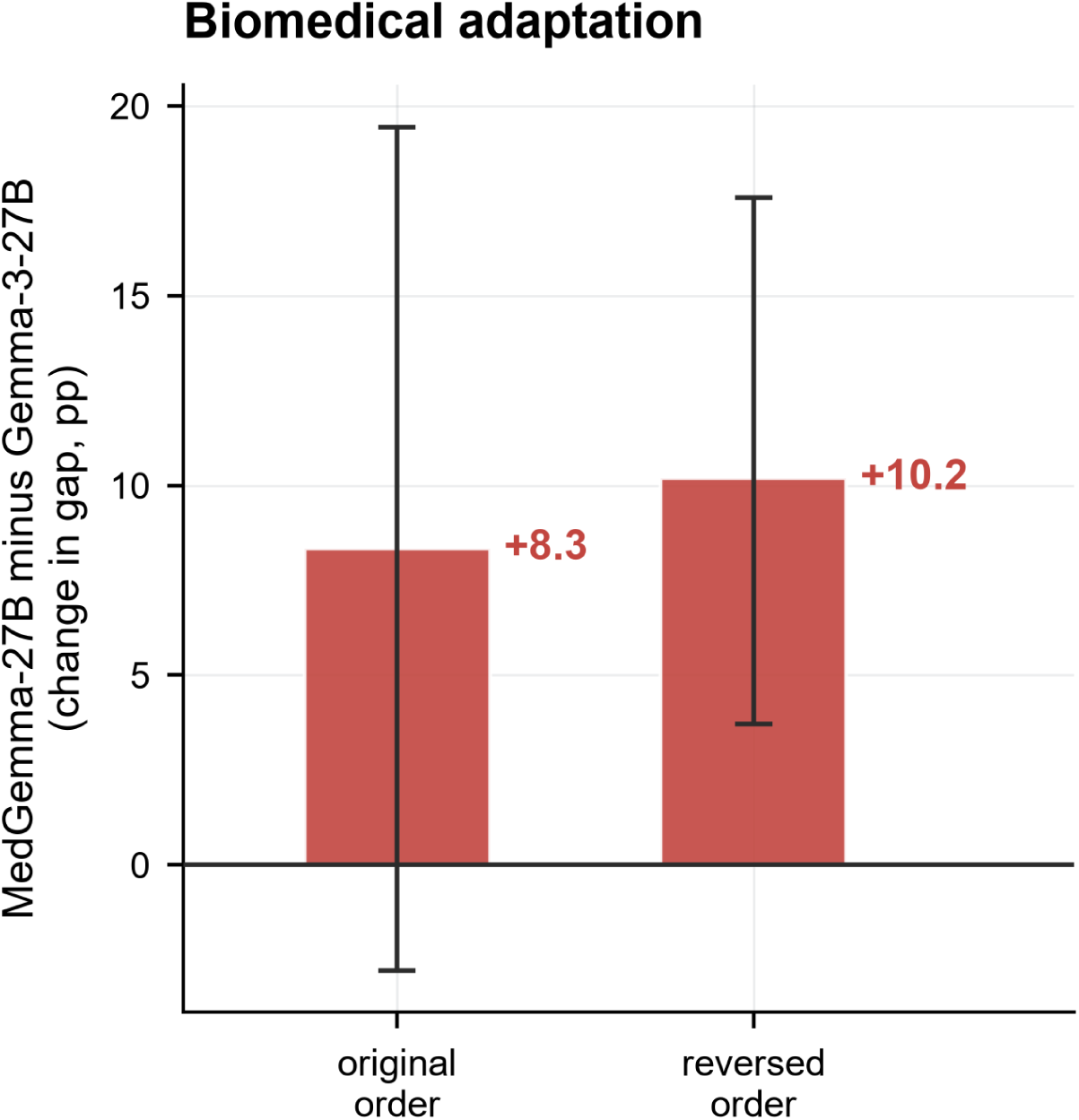
Biomedical adaptation. Difference in gap between MedGemma-27B and its base model, Gemma-3-27B, with the answer options in the original and reversed order. Error bars are 95% confidence intervals from 4,000 resamples of the 108 proteins. Original order, +8.3 points (95% CI −2.8 to +19.4); reversed order, +10.2 points (3.7 to 17.6). The two models were served by different hosts. The Med42-70B / Llama-3-70B pair is not shown because its base model gives one label for 89.3% of committed answers, so its gap cannot be interpreted

## Supplementary Tables

**Table S1**| Per-model results. All sixteen models across every arm: accuracy on habit-following and habit-contradicting interactions, scored both with abstentions counted as incorrect and on committed responses only; the resulting gap in each case; abstention rate; refusal rate on fabricated pairs; shift in answer distribution under option reversal and the gap under that ordering; the gap when questions are split by the model’s own stated habit rather than the database’s; agreement between the model’s stated habit and the database; discordant pair counts and McNemar *P*; and the gap under retrieval where collected. Models meeting the exclusion criterion are marked. *(16 rows, 19 columns)*

**Table S2** Blinded label audit. All forty audited interactions with their OmniPath sign, condition, cited PubMed identifiers, assigned verdict, and the verbatim sentence on which the verdict was based. The blinded worksheet as presented to the annotator is provided alongside. *(40 rows)*

**Table S3** Benchmark items. All 216 interactions with source and target gene symbols and UniProt accessions, ground-truth sign, condition, the source protein’s habit and habit strength, protein class, supporting publication count, OmniPath component, and the leave-one-out activation fraction, provided as a supplementary feature; the habit itself was computed including the tested interaction (Note S3).

**Table S4** Fabricated pairs. The 120 protein pairs with no documented interaction, screened against the complete OmniPath interaction table in both directions and matched to the benchmark interactions on source-protein network connectivity. *(120 rows)*

**Table S5** Habit probe responses. Every model’s stated belief about each protein’s typical regulatory direction, with confidence and rationale, alongside the direction derived from the database. *(1,727 rows: 16 models × 108 proteins, less one response lost to an endpoint error)*

**Table S6.**
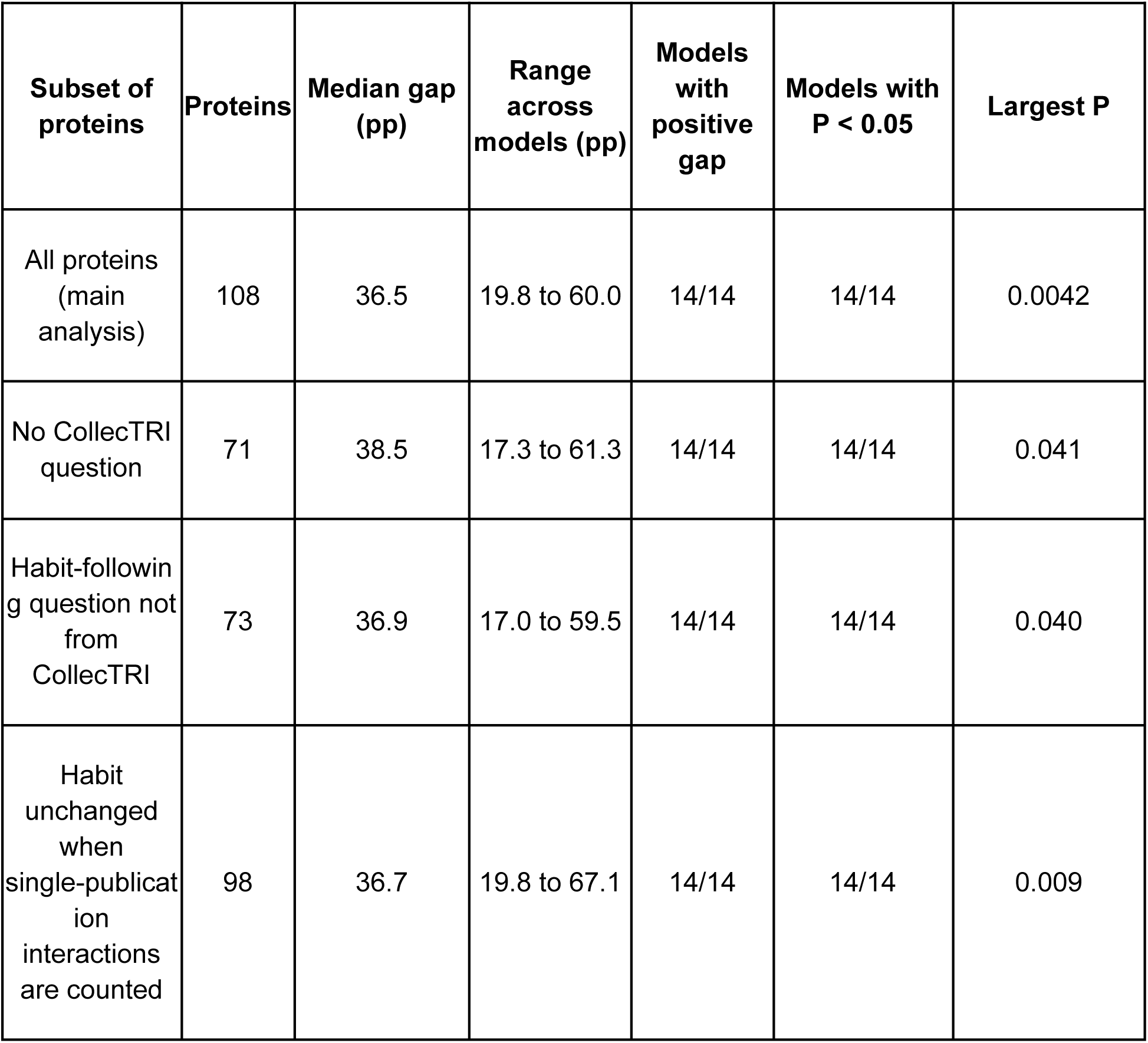
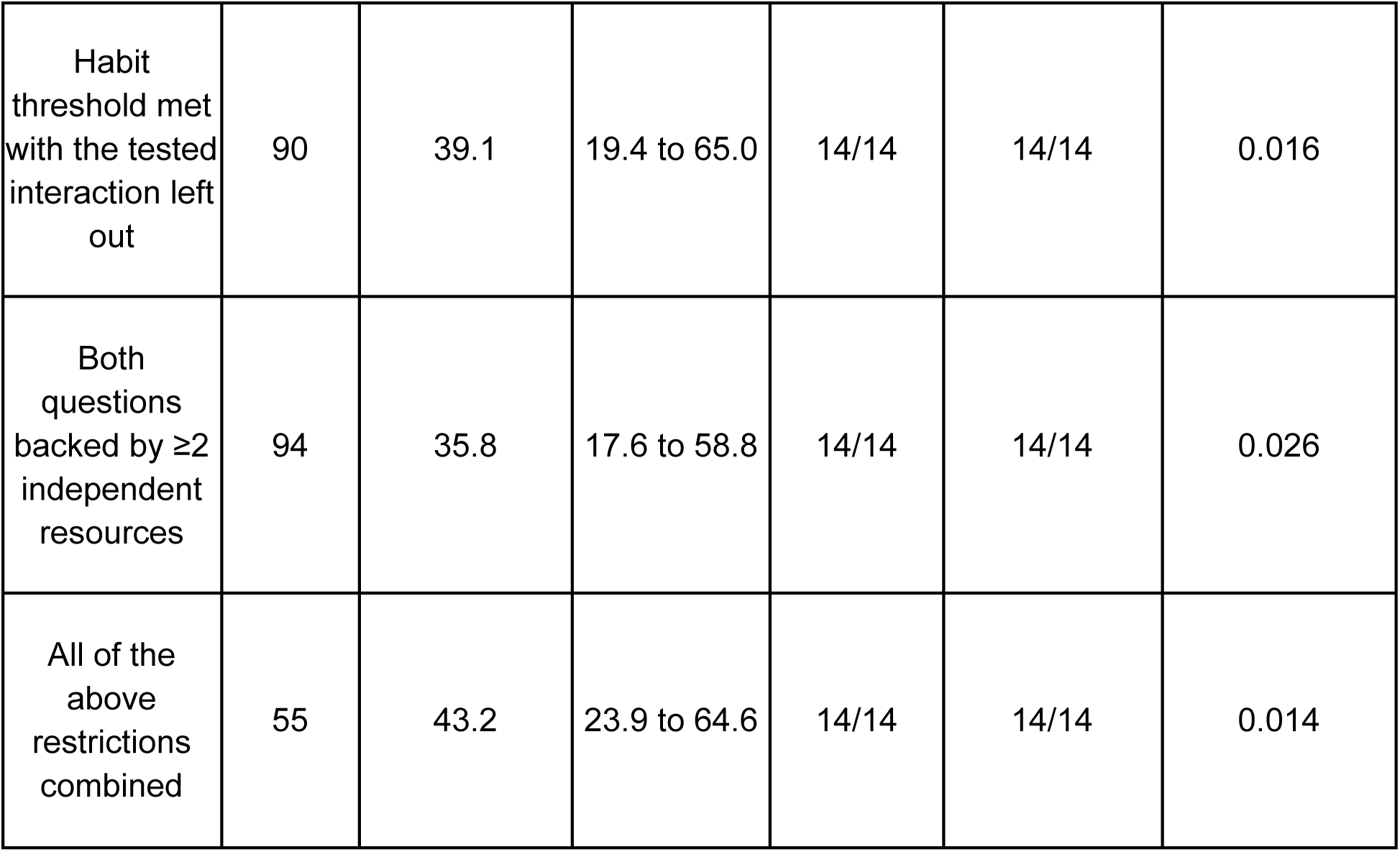
Robustness. The main analysis repeated on subsets of the 108 proteins, using the stored responses of the fourteen informative models. Subsets remove proteins with a CollecTRI question (whose signs can default to a transcription factor’s general role or to activation), proteins whose habit changes when single-publication interactions are counted or falls below threshold when the tested interaction is left out, and proteins whose interactions are supported by fewer than two independent resources. For each subset: the number of proteins, the median and range of the direction-balanced gap across models, the number of models with a positive gap and with permutation P < 0.05 after Holm correction, and the largest corrected P. Permutation tests used 10,000 draws for the main analysis and 2,000 for the subsets, so the smallest attainable corrected P is 0.0014 and 0.007 respectively. Subset rows at 0.007 are at that floor. Without CollecTRI questions, every remaining protein’s habit was unchanged when recomputed without CollecTRI data.

**Table S7** Direction-balanced and pooled gaps. For each of the sixteen models: the pooled gap, the gaps computed separately over habit-activating and habit-inhibiting proteins, their mean (the direction-balanced gap), and the same measures under the reversed answer order. The balanced measure is zero for any model answering with a single label throughout, whereas the pooled measure is ±29.6 points for such a model because the benchmark contains 70 habit-activating and 38 habit-inhibiting proteins. (16 rows)

## Notes

https://github.com/tauheedsyed/SigHabitBench

https://doi.org/10.5281/zenodo.23843873

### Competing Interest Statement

The authors have declared no competing interest.

## References

Coelho ED, Arrais JP, Oliveira JL. From protein-protein interactions to rational drug design: are computational methods up to the challenge? Curr Top Med Chem. 2013;13(5): 602–618. doi:10.2174/1568026611313050005

Li Z, Ivanov AA, Su R, Gonzalez-Pecchi V, Qi Q, Liu S, et al. The OncoPPi network of cancer-focused protein–protein interactions to inform biological insights and therapeutic strategies. Nat Commun. 2017;8: 14356. doi:10.1038/ncomms14356

Fahrner LJ, Chen E, Topol E, Rajpurkar P. The generative era of medical AI. Cell. 2025;188(14): 3648–3660. doi:10.1016/j.cell.2025.05.018

Wang Z, Jin Q, Wei CH, Tian S, Lai PT, Zhu Q, et al. GeneAgent: self-verification language agent for gene-set analysis using domain databases. Nat Methods. 2025;22(8): 1677–1685. doi:10.1038/s41592-025-02748-6

Wu X, Jo S, Zeng Y, Das A, Zhang TH, Patel P, et al. ReguloGPT: harnessing GPT for end-to-end knowledge graph construction of molecular regulatory pathways. In: 2024 IEEE EMBS International Conference on Biomedical and Health Informatics (BHI); 2024. pp. 1–8. doi:10.1109/BHI62660.2024.10913581

Hu M, Alkhairy S, Lee I, Pillich RT, Fong D, Smith K, et al. Evaluation of large language models for discovery of gene set function. Nat Methods. 2025;22(1): 82–91. doi:10.1038/s41592-024-02525-x

Huang K, Zhang S, Wang H, Qu Y, Lu Y, Li R, et al. Autonomous biomedical research with an artificial intelligence agent. Science. 2026;393(6813): eadz4351. doi:10.1126/science.adz4351

Bu D, Sun J, Li K, He Z, Huang W, Hu J, et al. Empowering AI data scientists using a multi-agent LLM framework with self-evolving capabilities for autonomous, tool-aware biomedical data analyses. Nat Biomed Eng. 2026 Mar 30. doi:10.1038/s41551-026-01634-6

Zhou J, Zhang B, Li G, Chen X, Li H, Xu X, et al. An AI agent for fully automated multi-omic analyses. Adv Sci (Weinh). 2024;11(44): 2407094. doi:10.1002/advs.202407094

Jin R, Zhang Z, Wang M, Cong L. STELLA: self-evolving LLM agent for biomedical research. arXiv:2507.02004 [Preprint]. 2025. doi:10.48550/arXiv.2507.02004

Ferber D, El Nahhas OSM, Wölflein G, Wiest IC, Clusmann J, Leßmann ME, et al. Development and validation of an autonomous artificial intelligence agent for clinical decision-making in oncology. Nat Cancer. 2025;6(8): 1337–1349. doi:10.1038/s43018-025-00991-6

Yao Z, Zhang Z, Tang C, Bian X, Zhao Y, Yang Z, et al. MedQA-CS: objective structured clinical examination (OSCE)-style benchmark for evaluating LLM clinical skills. Proc Conf. 2026;2026: 6183–6257. doi:10.18653/v1/2026.eacl-long.292

Krithara A, Nentidis A, Bougiatiotis K, Paliouras G. BioASQ-QA: a manually curated corpus for biomedical question answering. Sci Data. 2023;10(1): 170. doi:10.1038/s41597-023-02068-4

Jin D, Pan E, Oufattole N, Weng WH, Fang H, Szolovits P. What disease does this patient have? A large-scale open domain question answering dataset from medical exams. Appl Sci. 2021;11(14): 6421. doi:10.3390/app11146421

Hendrycks D, Burns C, Basart S, Zou A, Mazeika M, Song D, et al. Measuring massive multitask language understanding. In: International Conference on Learning Representations (ICLR); 2021. Available from: https://arxiv.org/abs/2009.03300

Tang X, Qian B, Gao R, Chen J, Chen X, Gerstein MB. BioCoder: a benchmark for bioinformatics code generation with large language models. Bioinformatics. 2024;40(Suppl 1): i266–i276. doi:10.1093/bioinformatics/btae230

Li J, Shringarpure S, Wong E, Ho A. GeneBench-Pro: evaluating multistage statistical reasoning in genomics, quantitative biology, and translational biomedicine. bioRxiv [Preprint]. 2026. doi:10.64898/2026.06.29.735386

Shang X, Liao X, Ji Z, Hou W. Benchmarking large language models for genomic knowledge with GeneTuring. Brief Bioinform. 2025;26(5): bbaf492. doi:10.1093/bib/bbaf492

Huang X, Xiao M, Qin C, Long Q, Chen J, Zhou Y, et al. SciHorizon-Gene: benchmarking LLM for life sciences inference from gene knowledge to functional understanding. In: Proceedings of the 32nd ACM SIGKDD Conference on Knowledge Discovery and Data Mining V.2; 2026. pp. 9137–9148. doi:10.1145/3770855.3817489

Wei S, Chen P, Dong L, Luo Y, Wang L, Zhang P, et al. BIOME-Bench: a benchmark for biomolecular interaction inference and multi-omics pathway mechanism elucidation from scientific literature. arXiv:2512.24733 [Preprint]. 2025. doi:10.48550/arXiv.2512.24733

Azam M, Chen Y, Arowolo MO, Liu H, Popescu M, Xu D. A comprehensive evaluation of large language models in mining gene relations and pathway knowledge. Quant Biol. 2024;12(4): 360–374. doi:10.1002/qub2.57

Noel L, Hsiao YW, He Y, Hung A, Cui X, Ray E, et al. Benchmarking large language models for identifying transcription factor regulatory interactions. Bioinformatics. 2026;42(1): btaf653. doi:10.1093/bioinformatics/btaf653

Türei D, Schaul J, Palacio-Escat N, Bohár B, Bai Y, Ceccarelli F, et al. OmniPath: integrated knowledgebase for multi-omics analysis. Nucleic Acids Res. 2026;54(D1): D652–D660. doi:10.1093/nar/gkaf1126

Farquhar S, Kossen J, Kuhn L, Gal Y. Detecting hallucinations in large language models using semantic entropy. Nature. 2024;630(8017): 625–630. doi:10.1038/s41586-024-07421-0

Kandpal N, Deng H, Roberts A, Wallace E, Raffel C. Large language models struggle to learn long-tail knowledge. In: Proceedings of the 40th International Conference on Machine Learning. PMLR 202; 2023. pp. 15696–15707. Available from: https://proceedings.mlr.press/v202/kandpal23a.html

Müller-Dott S, Tsirvouli E, Vazquez M, Ramirez Flores RO, Badia-i-Mompel P, Fallegger R, et al. Expanding the coverage of regulons from high-confidence prior knowledge for accurate estimation of transcription factor activities. Nucleic Acids Res. 2023;51(20): 10934–10949. doi:10.1093/nar/gkad841

Pezeshkpour P, Hruschka E. Large language models sensitivity to the order of options in multiple-choice questions. In: Findings of the Association for Computational Linguistics: NAACL 2024. Mexico City: Association for Computational Linguistics; 2024. pp. 2006–2017. doi:10.18653/v1/2024.findings-naacl.130

Zheng C, Zhou H, Meng F, Zhou J, Huang M. Large language models are not robust multiple choice selectors. arXiv:2309.03882 [Preprint]. 2023. doi:10.48550/arXiv.2309.03882

Sellergren A, Kazemzadeh S, Jaroensri T, Kiraly A, Traverse M, Kohlberger T, et al. MedGemma technical report. arXiv:2507.05201 [Preprint]. 2025. doi:10.48550/arXiv.2507.05201

Christophe C, Kanithi PK, Raha T, Khan S, Pimentel MAF. Med42-v2: a suite of clinical LLMs. arXiv:2408.06142 [Preprint]. 2024. doi:10.48550/arXiv.2408.06142

