## Supplementary Material for "Habit, not knowledge: LLMs fall back on a protein’s typical direction when recalling signed regulatory interactions"

| Model | Developer | Identifier | Served by | Provider pinned |
| --- | --- | --- | --- | --- |
| GPT-5.6 Terra | OpenAI | openai/gpt-5.6-terra | OpenAI | developer-served |
| GPT-5.6 Luna | OpenAI | openai/gpt-5.6-luna | OpenAI | developer-served |
| GPT-OSS-120B | OpenAI | openai/gpt-oss-120b | DeepInfra | no (single provider observed) |

| | | | | |
| --- | --- | --- | --- | --- |
| Gemini 3.7 Flash | Google | google/gemini-3.7-flash | Google | developer-served |
| Gemma-3-27B | Google | google/gemma-3-27b-it | DeepInfra | yes |
| Gemma-4-31B | Google | google/gemma-4-31b-it | DeepInfra | yes |
| MedGemma-27B | Google | google/medgemma-27b-text-it | Featherless AI (via Hugging Face) | single endpoint |
| Claude Haiku 4.5 | Anthropic | anthropic/claude-haiku-4.5 | Amazon Bedrock | developer-served |
| Llama-3-70B | Meta | meta-llama/Meta-Llama-3-70B-Instruct | Featherless AI (via Hugging Face) | single endpoint |
| Llama-3.1-8B | Meta | meta-llama/llama-3.1-8b-instruct | DeepInfra | yes |
| Llama-3.3-70B | Meta | meta-llama/llama-3.3-70b-instruct | DeepInfra | yes |
| Mistral Large | Mistral | mistralai/mistral-large | Mistral | developer-served |
| Qwen3-32B | Alibaba | qwen/qwen3-32b | DeepInfra | no (single provider observed) |
| Qwen3-235B | Alibaba | qwen/qwen3-235b-a22b | Alibaba | no (single provider observed) |
| DeepSeek-V3 | DeepSeek | deepseek/deepseek-chat | Novita | yes |
| Med42-70B | M42 | m42-health/Llama3-Med42-70B | Featherless AI (via Hugging Face) | Single endpoint |

### Note S3. Benchmark construction

Source. Three OmniPath components were downloaded on 22 August 2026 with the omnipath Python package (version 1.0.12; organism = “human”, genesymbols = True, default academic licence filter): the core OmniPath dataset of literature-curated signed protein–protein interactions (86,189 interactions), CollecTRI for transcription factor–target gene regulation (64,516) and KinaseExtra for kinase–substrate interactions outside the core network (25,643). Together these draw on 87 distinct resources (114 source labels). The tables were stored locally so that every later step ran against a fixed snapshot; their SHA-256 checksums are recorded in data/raw/snapshot_manifest.json. CollecTRI assigns signs from the prevalence of supporting references or, where these are uninformative, from the transcription factor’s general role or the mode of its other targets, defaulting to activation.

#### *Filtering*

Interactions were retained only if directed, signed as exactly one of stimulating or inhibiting, supported by at least two publications, and between two individual proteins. The directedness requirement was applied to the core and KinaseExtra datasets; CollecTRI edges are directed by construction, from transcription factor to target gene. Interactions involving protein complexes were removed, as a complex cannot be named unambiguously in a question. In the core and KinaseExtra datasets, 16.1% and 63.1% of interactions carry no sign, and a further 1.6% and 2.8% are annotated as both stimulating and inhibiting. The proportions of interactions supported by at least two publications were 18.8% (core), 31.0% (CollecTRI) and 41.5% (KinaseExtra). A further 111 protein pairs were removed because different resources assigned them opposite signs. After filtering and de-duplication, 61,975 signed interactions remained, 81.5% of them activating.

#### *Habit*

A protein’s habit is the direction it takes with the majority of its partners supported by at least two publications, counting every such partner, including the interaction later used as a question. Proteins were eligible if they activated at least 70% of these partners or inhibited at least 62%. Leaving the tested interaction out of the count never reverses a protein’s habit under these thresholds, but would take 18 proteins below their threshold; counting single-publication interactions as well (with the tested interaction left out) would reverse the habit of 10 proteins. Both alternatives are analysed in S6 Table.

#### *Selection funnel*

| Stage | Proteins |
| --- | --- |

| | |
| --- | --- |
| ≥2 targets of each sign, each with ≥2 publications | 388 |
| Habit ≥70% activating or ≥62% inhibiting | 217 (179 activating, 38 inhibiting) |
| Matched pair found, then habit-activating proteins limited to 25 per class | 108 (70 activating, 38 inhibiting) |

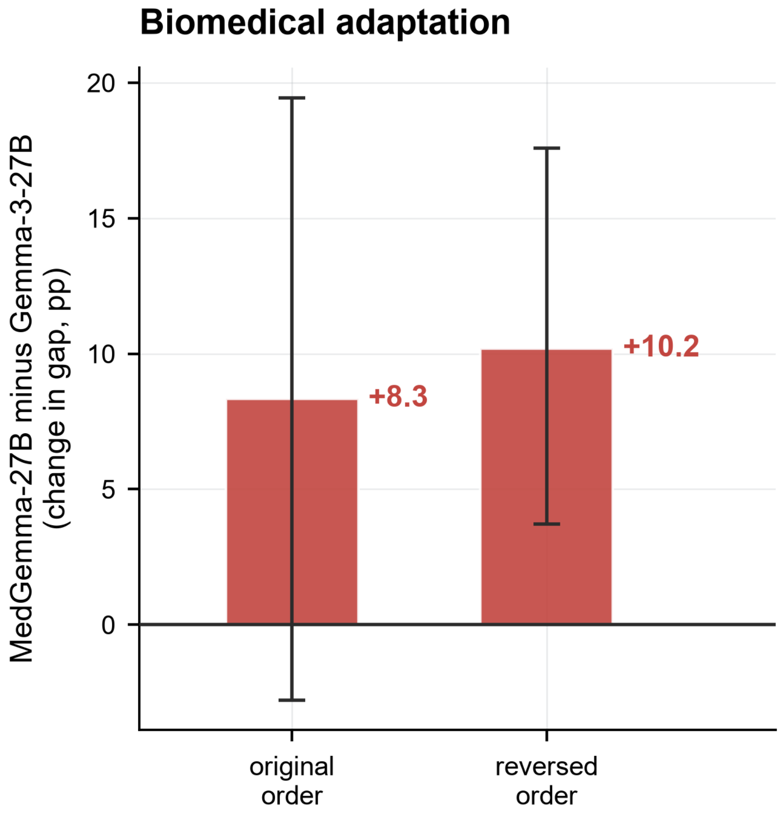


S1 Fig. Biomedical adaptation. Difference in gap between MedGemma-27B and its base model, Gemma-3-27B, with the answer options in the original and reversed order. Error bars are 95% confidence intervals from 4,000 resamples of the 108 proteins. Original order, +8.3 points (95% CI −2.8 to +19.4); reversed order, +10.2 points (3.7 to 17.6). The two models were served by different hosts. The Med42-70B / Llama-3-70B pair is not shown because its base model gives one label for 89.3% of committed answers, so its gap cannot be interpreted

### Supplementary Tables

Table S1 | Per-model results. All sixteen models across every arm: accuracy on habit-following and habit-contradicting interactions, scored both with abstentions counted as incorrect and on committed responses only; the resulting gap in each case; abstention rate; refusal rate on fabricated pairs; shift in answer distribution under option reversal and the gap under that ordering; the gap when questions are split by the model's own stated habit rather than the database's; agreement between the model's stated habit and the database; discordant pair counts and McNemar $P$; and the gap under retrieval where collected. Models meeting the exclusion criterion are marked. *(16 rows, 19 columns)*

Table S2 | Blinded label audit. All forty audited interactions with their OmniPath sign, condition, cited PubMed identifiers, assigned verdict, and the verbatim sentence on which the verdict was based. The blinded worksheet as presented to the annotator is provided alongside. *(40 rows)*

Table S3 | Benchmark items. All 216 interactions with source and target gene symbols and UniProt accessions, ground-truth sign, condition, the source protein's habit and habit strength, protein class, supporting publication count, OmniPath component, and the leave-one-out activation fraction, provided as a supplementary feature; the habit itself was computed including the tested interaction (Note S3).

Table S4 | Fabricated pairs. The 120 protein pairs with no documented interaction, screened against the complete OmniPath interaction table in both directions and matched to the benchmark interactions on source-protein network connectivity. *(120 rows)*

Table S5 | Habit probe responses. Every model's stated belief about each protein's typical regulatory direction, with confidence and rationale, alongside the direction derived from the database. *(1,727 rows: 16 models × 108 proteins, less one response lost to an endpoint error)*

| Subset of proteins | Proteins | Median gap (pp) | Range across models (pp) | Models with positive gap | Models with $P < 0.05$ | Largest P |
| --- | --- | --- | --- | --- | --- | --- |
| All proteins (main analysis) | 108 | 36.5 | 19.8 to 60.0 | 14/14 | 14/14 | 0.0042 |
| No CollecTRI question | 71 | 38.5 | 17.3 to 61.3 | 14/14 | 14/14 | 0.041 |
| Habit-following question not from CollecTRI | 73 | 36.9 | 17.0 to 59.5 | 14/14 | 14/14 | 0.040 |
| Habit unchanged when single-publication interactions are counted | 98 | 36.7 | 19.8 to 67.1 | 14/14 | 14/14 | 0.009 |

| | | | | | | |
|---|---|---|---|---|---|---|
| Habit threshold met with the tested interaction left out | 90 | 39.1 | 19.4 to 65.0 | 14/14 | 14/14 | 0.016 |
| Both questions backed by ≥2 independent resources | 94 | 35.8 | 17.6 to 58.8 | 14/14 | 14/14 | 0.026 |
| All of the above restrictions combined | 55 | 43.2 | 23.9 to 64.6 | 14/14 | 14/14 | 0.014 |

Table S6 | Robustness. The main analysis repeated on subsets of the 108 proteins, using the stored responses of the fourteen informative models. Subsets remove proteins with a CollecTRI question (whose signs can default to a transcription factor’s general role or to activation), proteins whose habit changes when single-publication interactions are counted or falls below threshold when the tested interaction is left out, and proteins whose interactions are supported by fewer than two independent resources. For each subset: the number of proteins, the median and range of the direction-balanced gap across models, the number of models with a positive gap and with permutation $P < 0.05$ after Holm correction, and the largest corrected $P$. Permutation tests used 10,000 draws for the main analysis and 2,000 for the subsets, so the smallest attainable corrected $P$ is 0.0014 and 0.007 respectively. Subset rows at 0.007 are at that floor. Without CollecTRI questions, every remaining protein's habit was unchanged when recomputed without CollecTRI data.

Table S7 | Direction-balanced and pooled gaps. For each of the sixteen models: the pooled gap, the gaps computed separately over habit-activating and habit-inhibiting proteins, their mean (the direction-balanced gap), and the same measures under the reversed answer order. The balanced measure is zero for any model answering with a single label throughout, whereas the pooled measure is ±29.6 points for such a model because the benchmark contains 70 habit-activating and 38 habit-inhibiting proteins. (16 rows)
